# Conservation and Modulation of Host Diel Transcriptional Programs in Nitroplast-Bearing and Nitroplast-Free *Braarudosphaera bigelowii*

**DOI:** 10.64898/2026.12.22.775972

**Authors:** Yugo Tsunoda, Kyoko Hagino, Minoru Kumazawa, Saki Tohyama, Shun’ichi Ishii, Shino Suzuki

## Abstract

The evolution of an endosymbiont into an organelle involves the integration of its functions with those of the host. In diverse eukaryotes, cellular activities are temporally organized over the diel light-dark cycle. The marine haptophyte *Braarudosphaera bigelowii* harbors the nitroplast, an evolutionarily young organelle that fixes nitrogen predominantly during the light period. However, how the host integrates the functions of the nitroplast into its own diel cellular activities remains poorly understood. To address this question, we examined host nuclear gene expression over the diel cycle in two closely related strains, the nitroplast-bearing strain FR-12 and the nitroplast-free strain HR19-19. Host nuclear genes encoding proteins predicted to be imported into the nitroplast exhibited pronounced diel expression, peaking around the light-to-dark transition or early in the dark period, with median transcript abundance declining to approximately 2-3% of the daily maximum around dawn. These expression patterns were largely retained in HR19-19 despite the absence of the nitroplast. The temporal organization of major host cellular functions was also broadly conserved between the strains. Transcripts associated with nitrogen-demanding processes, including translation, light harvesting, and chlorophyll biosynthesis, increased before dawn in both strains but remained elevated or increased further after dawn in FR-12, whereas they declined in HR19-19. These findings suggest that nitroplast-derived nitrogen may modulate the duration of biosynthesis-related gene expression within a shared host diel transcriptional program. More broadly, our results suggest that the host’s diel transcriptional program may provide a temporal framework for integrating the functions of a newly acquired organelle into its own cellular activities.

## Introduction

Biological nitrogen fixation is an important process that supplies biologically available nitrogen to ecosystems and supports primary production. In the ocean, symbiotic associations between nitrogen-fixing cyanobacteria and eukaryotic phytoplankton can make substantial contributions to this process^1,2^. The nitrogen-fixing cyanobacterium UCYN-A is a representative example. It has been detected in diverse marine environments, from tropical to polar waters, and has been estimated to account for approximately 20% of total nitrogen fixation in the tropical North Atlantic^3,4^. UCYN-A was first identified from nitrogenase gene sequences as an uncultivated marine cyanobacterium^5^ and was later found to live in association with haptophyte algae, including within the cells of *Braarudosphaera bigelowii*^6,7^. In 2024, evidence of coordinated cell division and the import of host-encoded proteins led to its recognition as a nitrogen-fixing organelle, termed the nitroplast^8^.

Compared with plastids and mitochondria, however, the nitroplast retains a much larger number of genes in its own genome (approximately 1,200 protein-coding genes) and relies less extensively on host-encoded proteins^8,9^. It is therefore considered to represent an early stage of genetic integration during organelle evolution. The association between *B. bigelowii* and the nitroplast is thus of interest in the context of marine nitrogen cycling, nitrogen-fixing symbioses, and the early stages of organelle evolution^10,11^. Although metabolic exchange and protein import have been documented in this system^7,8,12^, little is known about how the host integrates the functions of the nitroplast into its existing cellular activities. In particular, how host nuclear genes involved in functional interactions with the nitroplast are regulated remains poorly understood.

Across diverse eukaryotes, cellular activities are temporally organized through diel changes in gene expression. Light cues and endogenous clocks shape these diel expression patterns, which can be further modulated by changes in the metabolic state of the cell^13,14^. For hosts that receive nutrients from their symbionts, integrating these inputs to regulate gene expression over the diel cycle may be particularly important in coordinating cellular metabolic demands with nutrient supply^15–17^. In *B. bigelowii*, nitrogen fixation was estimated to meet 60 ± 11% of the nitrogen requirement for growth under the conditions tested^18^, with nitrogen fixation occurring predominantly during the light period^12,19^. However, how the host coordinates its nitrogen-demanding cellular processes with this diel pattern of nitrogen supply remains unknown.

Another important aspect of functional integration is the import of host-encoded proteins into the nitroplast. During the evolution of plastids and mitochondria, the nuclear encoding of organellar proteins is considered to have been central to integrating these organelles into the host cell and placing them under host control^20–22^. Nuclear genes encoding plastid- or mitochondrion-targeted proteins are often regulated differently from genes encoding cytosolic proteins with equivalent functions^23,24^, and their expression can be further adjusted to organelle status through organelle-to-nucleus (retrograde) signaling^21^. However, little is known about the diel expression patterns of nuclear genes encoding proteins targeted to evolutionarily young organelles such as the nitroplast, or the extent to which these patterns depend on the presence of the organelle.

*B. bigelowii* can survive and grow without the nitroplast under laboratory culture conditions^25^, providing a rare opportunity to investigate host gene expression in the presence and absence of a recently acquired organelle. Here, we examined the diel transcriptomes of the nitroplast-bearing strain FR-12 and the newly cultivated nitroplast-free strain HR19-19, focusing on host nuclear genes potentially involved in functional interactions with the nitroplast. We identified characteristic diel expression patterns of genes encoding putative nitroplast-targeted proteins and genes associated with cellular nitrogen use and acquisition. Comparison of the two strains revealed both conserved and distinct features of these expression patterns, suggesting that nitrogen-dependent modulation of host gene expression may be superimposed on a shared diel transcriptional framework. These findings provide insights into how the functions of a newly acquired organelle may be integrated into the existing regulatory programs of its host.

## Materials and Methods

### Cultivation of B. bigelowii

Surface seawater used to establish the *B. bigelowii* strains FR-12 (NIES-4441) and HR19-19 was collected at Furue Port, Nagasaki, Japan (33.36627°N, 129.517721°E), on 1 May 2018 and Haruno Port, Kochi, Japan (33.468629°N, 133.507337°E), on 5 May 2019, respectively. FR-12 was previously established as described by Coale et al. (2024)^8^, and HR19-19 was newly established using the same procedure. Briefly, concentrated seawater samples were precultured in f/2 medium^26^ supplemented with Gelidium jelly extract and GeO₂. Individual *B. bigelowii* cells were then isolated using glass capillaries under an inverted microscope, washed with sterile seawater, and cultured at 18°C under a 12-h light/12-h dark cycle. Although the founding cell of HR19-19 likely harbored a nitroplast, the established culture was nitroplast-free, suggesting that the nitroplast was lost during early cultivation. Such loss during laboratory cultivation has also been reported previously^25^.

### DNA/RNA extraction, sequencing and metagenomic assembly

For diel transcriptomic analysis, both *B. bigelowii* strains were grown in batch culture in f/2 medium supplemented with *Gelidium* jelly extract at 18°C under a 12-h light/12-h dark cycle. Both strains were acclimated to these conditions for three weeks before the experiment. Sampling began three days after subculturing. Cells were harvested at six time points (ZT0, ZT2, ZT6, ZT12, ZT14, and ZT18) by centrifugation at 12,000 rpm for 3 min. Sampling times are given as Zeitgeber time (ZT), the number of hours after lights-on. For each strain, two independent cultures were sampled at each time point as biological replicates. The ZT0 and ZT12 samples were collected immediately before the scheduled lights-on and lights-off transitions, respectively. ZT0 samples were protected from light throughout cell harvesting. Total DNA and RNA were simultaneously extracted from the frozen samples using the ZymoBIOMICS DNA/RNA Miniprep Kit (Zymo Research, Irvine, CA, USA), following the manufacturer’s instructions. Cell disruption was performed by bead-beating for 10 min at the 3000 rpm speed of a Vortex-Genie 2 (Scientific Industries, Bohemia, NY, USA) equipped with a 24-tube Vortex Adapter (QIAGEN, Venlo, the Netherlands). Following cell lysis, DNA and RNA were separately purified using the column-based separation procedures provided in the kit. The concentrations of the extracted nucleic acids were determined using a Qubit 2.0 Fluorometer (Thermo Fisher Scientific, Waltham, MA, USA).

For transcriptome characterization of *B. bigelowii* strain FR-12, two strand-specific mRNA-seq libraries were prepared from samples collected at 6 h (light phase) and 18 h (dark phase) using the TruSeq Stranded mRNA Library Prep Kit (Illumina, San Diego, CA, USA). In addition, metatranscriptomic libraries were generated from RNA samples collected at six time points throughout the diel cycle for both *B. bigelowii* strains using the same library preparation kit, except that the eukaryotic mRNA enrichment step was replaced with rRNA depletion using Ribo-Zero (Illumina). All libraries were barcoded using the TruSeq RNA CD Index Plate (Illumina) and subsequently sequenced on an Illumina HiSeq X platform (2 × 150 bp paired-end sequencing) at Macrogen Japan.

For metagenomic analysis of the FR-12 culture, two DNA libraries were prepared using the Nextera DNA Flex Library Prep Kit (Illumina). One library was prepared from DNA co-extracted with RNA for diel transcriptomic analysis, and the other from DNA extracted using the same procedure from *B. bigelowii* cells retained on a 10-µm filter. Both libraries were sequenced, and metagenome-assembled genomes (MAGs) were reconstructed separately from each dataset using CLC Genomics Workbench (v8.6.1). The resulting MAGs were compared, yielding 35 bacterial MAGs, the UCYN-A2 genome, and draft plastid and mitochondrial genomes of *B. bigelowii*. These genomes are available from NCBI under BioProject PRJNA701838. The metagenomic assemblies also yielded a draft nuclear genome of *B. bigelowii*, which was used as a decoy reference for transcript quantification (see below). Bacterial MAG quality and phylogenetic affiliation were assessed using CheckM2^27^ and GTDB-Tk^28^, respectively (Table S1). Bacterial MAGs with CheckM2-estimated contamination below 5% were used as references for bacterial-read filtering prior to transcriptome assembly.

### 18S rRNA typing of HR19-19

The nuclear 18S rRNA sequence of HR19-19 was reconstructed from quality-filtered RNA-seq reads of one library (ZT0, replicate 1). Read pairs in which at least one read mapped to the 18S rRNA sequence of *B. bigelowii* NIES-3865 (type III; GenBank LC595680)^25^ were selected using minimap2 v2.31 (-x sr), normalized to a target depth of 150 with BBNorm (BBTools v40.02), and assembled with rnaSPAdes (SPAdes v4.3.0)^29^ using default parameters. The 18S rRNA region (1,797 bp) was then extracted from the resulting contig. To verify this sequence and to count nucleotides at each position, the reads were mapped back to the contig with minimap2^30^. Only primary alignments of properly paired reads were used. Bases with a Phred quality score below 30 were excluded, as were the first 10 and last 5 bases of each read, to avoid mismatches near read ends such as those introduced by random-hexamer priming. At every position, the majority nucleotide matched the assembled sequence.

To determine the 18S type, the reconstructed sequence was aligned with 35 published 18S rRNA sequences of the *B. bigelowii* species complex whose types had been reported^6,31^, including those of FR-12 (LC872806) and FR-21 (LC872807), using MAFFT v7.471 (G-INS-i)^32^. Pairwise identity was calculated over the region shared by each pair of sequences. Alignment positions at which type III sequences consistently differed from those of at least one other type were defined as diagnostic positions (18 positions). At these positions, the proportion of reads carrying each nucleotide was calculated from the read alignments described above.

### Transcriptome assembly

A reference transcriptome was assembled de novo using paired-end RNA-seq reads from the two FR-12 libraries enriched for eukaryotic mRNA. The reads were quality-filtered and adapter-trimmed using fastp^33^, depleted of rRNA using SortMeRNA^34^, and filtered against bacterial and organellar reference genomes using BBSplit. The reference genomes used for this filtering were the bacterial MAGs with CheckM2-estimated contamination below 5%, together with the UCYN-A2 and *B. bigelowii* plastid and mitochondrial genomes described above. The retained reads were independently assembled using Trinity (v2.15.2)^35^ and rnaSPAdes (v4.2.0)^29^. The resulting assemblies were combined and processed using EvidentialGene^36^ to obtain a curated transcript set, including alternative transcripts. The final reference transcriptome comprised 105,157 transcripts representing 39,577 loci (Table S2). Assembly completeness was assessed using BUSCO (v6.0.0)^37^ with the eukaryota_odb12 dataset, yielding 80.6% complete, 11.6% fragmented, and 7.8% missing orthologs. Given that incomplete recovery of conserved eukaryotic BUSCO markers has also been reported for chromosome-scale haptophyte genome assemblies^38^, this transcript set was considered sufficiently comprehensive for use as a reference in subsequent gene expression and annotation analyses.

### Quantification of gene expression and functional annotation

Paired-end RNA-seq reads were adapter-trimmed and quality-filtered using fastp. Transcript abundances were quantified for both strains against the reference transcriptome using Salmon (v1.10.3)^39^, with selective alignment and sequence- and GC-bias correction. The Salmon index included decoy sequences obtained from metagenomic assemblies described above, comprising bacterial genomes as well as the draft nuclear genome and the plastid and mitochondrial genomes of *B. bigelowii*.

Transcript-to-gene assignments were obtained from the EvidentialGene *.pubids file, with transcripts sharing the same PublicGeneID treated as a single gene. Transcript-level abundances were summarized at the gene level using tximport (countsFromAbundance = “lengthScaledTPM”)^40^. Throughout the transcriptome analyses, these EvidentialGene-defined transcript groups are referred to as genes. For each strain, low-expression genes were filtered using edgeR’s filterByExpr, and the remaining counts were normalized using the trimmed mean of M values (TMM) method and converted to log₂ counts per million (CPM; prior count = 2). A representative protein sequence for each gene was functionally annotated using InterProScan (v5.78-109.0)^41^, eggNOG-mapper (v2.1.13)^42^ and dbCAN (v5.2.9)^43^.

Library quality was assessed on the filtered, normalized data of each strain, and one HR19-19 library (ZT12, replicate 1) was identified as an outlier (Fig. S1). 33.1% of genes retained after filtering had zero counts (the floor value of log₂ CPM), compared with 2.8–12.5% in the other HR19-19 libraries and 2.5–9.7% in FR-12. Among 11,939 genes with log₂CPM ≥ 2 in all 11 other HR19-19 libraries, 1,505 (12.61%) were at this floor in ZT12_REP1. The corresponding proportions were 0.01–0.82% in the other HR19-19 libraries when each was assessed against the remaining 11 libraries. This loss of detection was unlikely to reflect a reproducible ZT12 expression trough and could distort temporal expression profiles and estimates of variability. The library was therefore excluded, and low-expression filtering, TMM normalization, and log₂CPM calculation were repeated using the remaining 11 HR19-19 libraries. Consequently, ZT12 is represented in HR19-19 by a single library (ZT12, replicate 2): wherever time-point means of HR19-19 are used below, including in the figures, the ZT12 value is that of this library, and analyses that require two replicates at every time point were restricted to the other five time points (see below).

### Analysis of rhythmicity and diel variation in transcript abundance

Gene rhythmicity was assessed separately for FR-12 and HR19-19 using BooteJTK^44^ on the five time points with two biological replicates in both strains (ZT0, 2, 6, 14 and 18; ZT12 was excluded because only one HR19-19 library remained at this time point), with a fixed period of 24 h, candidate phases of 0–22 h and asymmetries of 2–22 h (both at 2-h intervals), and 50 bootstrap resamplings with two replicates per time point. Genes with Benjamini–Hochberg-adjusted Gamma P values (GammaBH) < 0.05 were classified as rhythmic.

To examine whether the smaller number of read pairs mapped to the reference transcriptome in the HR19-19 libraries (Table S3) affected this analysis, the read pairs assigned to transcripts by Salmon in each FR-12 library were randomly subsampled without replacement to the number of mapped read pairs in the corresponding HR19-19 library (the FR-12 library corresponding to the excluded HR19-19 library was omitted), and the subsampled data were processed and analyzed in the same way as the original data. In ten independent subsamplings, on average 25,680 genes were retained after low-expression filtering, of which 18,290 (71.2%) were classified as rhythmic (72.3% in the original FR-12 data), confirming that the proportion of genes classified as rhythmic was little affected by this difference in the number of mapped read pairs.

To compare the magnitude of diel variation in transcript abundance, we analyzed the 25,476 genes retained after low-expression filtering in both strains. Because ZT12 was represented by a single library in HR19-19, this time point was excluded from both strains, and the comparison used the five time points with two biological replicates in each strain (ZT0, 2, 6, 14 and 18). For each gene and strain, the between-time-point standard deviation (SD) was estimated from the log₂ CPM values at these time points using a one-way ANOVA variance-component estimator.

Specifically, half the pooled within-time-point variance was subtracted from the variance of the five time-point means, and negative estimates were set to zero before taking the square root. The resulting SDs were compared between strains, and their log₂ ratio (HR19-19/FR-12) was examined against mean expression in FR-12 (mean log₂ CPM of the ten samples at these time points). Genes with zero SD in either strain were excluded from the ratio analysis. The median and interquartile range of the ratios were calculated in 20 equal-count bins of mean expression.

### Comparison of diel expression phase between strains

The diel expression phase of each gene rhythmic in both strains (BooteJTK, GammaBH < 0.05) was estimated as the acrophase of a single-component cosinor model with a fixed period of 24 h. For each gene and strain, the model y(t) = M + β cos(2πt/24) + γ sin(2πt/24), where t is the sampling time (ZT, h), was fitted by ordinary least squares to the replicate-averaged log₂ CPM values at the six time points, and the acrophase, defined as the time at which the fitted curve reaches its maximum, was calculated as atan2(γ, β) × 24/(2π) and expressed as ZT (0–24 h). For each gene, the phase difference between the strains was calculated as the acrophase in HR19-19 minus that in FR-12 and wrapped to the range from −12 h to +12 h, so that negative values indicate an earlier acrophase in HR19-19. Phase differences were summarized by the interquartile range of signed differences, the median absolute difference, and the proportions of genes with absolute phase differences of 2 h or less and 4 h or less, which correspond to the shortest and the mean interval between consecutive sampling time points, respectively.

### Identification of genes encoding putative nitroplast-targeted proteins

Genes encoding putative nitroplast-targeted proteins were identified based on the proteomic data and the UCYN-A transit peptide (uTP) reported by Coale et al. (2024)^8^. Reciprocal best hits (RBHs) were identified using MMseqs2 between the protein sequences predicted from our reference transcriptome and those used for the proteomic analysis by Coale et al. (2024)^8^. Proteins in our reference set whose RBHs were significantly enriched in isolated UCYN-A relative to whole-cell samples were retained as candidates.

To detect uTP sequences, a profile hidden Markov model (HMM) was constructed from *B. bigelowii* protein sequences reported by Coale et al. (2024)^8^ to be enriched in UCYN-A samples and to contain a uTP. These sequences were aligned using COBALT^45^, and the alignment was trimmed to the conserved C-terminal region and used to construct the profile HMM with hmmbuild in HMMER. Protein sequences from our reference transcriptome were searched against this profile using hmmsearch. Hits were retained if the independent domain E-value was ≤ 10⁻³ and the end of the domain envelope was within 200 amino acid residues of the C terminus of the protein. For proteins with multiple hits satisfying these criteria, the hit with the lowest independent domain E-value was retained. Genes encoding proteins that satisfied both the RBH-based enrichment criterion and the uTP detection criterion were defined as genes encoding putative nitroplast-targeted proteins (Table S4).

### Analysis of diel expression patterns of genes encoding putative nitroplast-targeted proteins

For the genes encoding putative nitroplast-targeted proteins that were rhythmic in both strains (BooteJTK, GammaBH < 0.05), acrophases and phase differences between the strains were calculated and summarized as described above. In addition, the proportion of these genes whose acrophases fell between ZT10 and ZT18, that is, around the light-to-dark transition and in the first half of the dark period, was calculated for each strain. The similarity of the diel expression profiles of the two strains was measured for each of these genes by Pearson’s correlation coefficient between the replicate-averaged log₂ CPM values of FR-12 and HR19-19 at the six time points. Diel amplitude was measured by the between-time-point SD described above. To describe changes in transcript abundance over the diel cycle, log₂ CPM values of each gene were expressed relative to the daily maximum of the same strain, defined as the highest of the six replicate-averaged log₂ CPM values, and converted to percentages of the daily maximum (100 × 2^Δ, where Δ is the difference in log₂ CPM from the daily maximum). Because log₂ CPM values were calculated with a prior count, these percentages are upper bounds at time points with zero counts.

To examine whether the features of diel expression of these genes could be attributed to the protein families to which they belong, a comparison set was defined as the genes that had been assigned by eggNOG-mapper^42^ to the same eggNOG orthologous group at the root level as at least one of these genes, but were not themselves classified as encoding nitroplast-targeted proteins.

### Peak-timing clustering and GO enrichment analysis

For each strain, rhythmic genes were assigned to six peak-timing clusters (ZT0, ZT2, ZT6, ZT12, ZT14, and ZT18) based on the time point at which replicate-averaged log₂ CPM was highest. Ties were assigned to the earlier time point. Gene Ontology (GO)^46^ annotations obtained from eggNOG-mapper and InterProScan were combined for each gene, retaining only GO terms recognized by GO.db. GO enrichment was analyzed using topGO (nodeSize = 5), with all rhythmic genes assigned to peak-timing clusters as the background, separately for biological process, molecular function, and cellular component. Enrichment was tested using Fisher’s exact test (classic algorithm), with Benjamini–Hochberg correction applied separately within each cluster and ontology. GO terms were considered significantly enriched when the adjusted P value was < 0.05, the topology-aware weight01 algorithm gave P < 0.05, and at least three genes in the cluster were annotated with the term. Fold enrichment was calculated as the ratio of observed to expected gene counts.

### Functional categories of enriched GO terms

The GO terms significantly enriched in each strain were assigned to 23 functional categories representing major cellular functions, each defined by a set of anchor GO terms (201 in total; Table S7). A term was assigned to a category when the term itself or one of its ancestors in the GO graph (GO.db; is_a, part_of, and regulates relations) was an anchor term of that category. Anchor terms that were ancestors of another anchor term found for the same term were disregarded; a term whose remaining anchor terms belonged to two categories was assigned to both, and a term without an anchor term was left unassigned. For each strain and category, the enriched terms were counted in each peak-timing cluster, with a term enriched in two clusters counted in both. Categories with at least three enriched terms in both strains were compared between the strains by the cluster containing the most terms, with clusters regarded as adjacent according to the order of the six sampled time points within the 24-h cycle, including the ZT18– ZT0 transition.

### Phylogenetic analysis of LHC proteins

The dataset of light-harvesting complex (LHC) protein sequences (272 sequences in total) was assembled based on the sequence set of Kumazawa et al. (2022). This set was supplemented with Haptophyta LHCI and LHCII sequences available in the Protein Data Bank (PDB) and with LHC sequences of *Braarudosphaera bigelowii* obtained from transcriptome data. Sequences were aligned using the E-INS-i algorithm implemented in MAFFT v7.526^32^. The resulting alignment was trimmed using ClipKIT v2.14.0^47^ with the smart-gap mode, which reduced the alignment length from 1,440 to 929 sites (511 sites, 35.5%, removed). A maximum-likelihood phylogenetic tree was inferred using IQ-TREE v3.1.3^48^. The best-fit substitution model was selected from the LG and Q.pfam model families using ModelFinder, and Q.pfam+F+R7 was chosen according to the Bayesian information criterion (BIC). Branch support was assessed using the ultrafast bootstrap approximation (UFBoot, 1,000 replicates). The resulting tree was visualized using iTOL v7.6^49^.

LHC sequences of *B. bigelowii* were identified based on the InterPro annotation (IPR022796), and classified into subfamilies according to their positions in the phylogenetic tree relative to the reference sequences of *Chaetoceros gracilis*, *Phaeodactylum tricornutum*, and *Thalassiosira pseudonana* defined by Kumazawa et al. (2022)^50^. To infer the localization of each LHC, we used the LHCs in the previously reported PSI-LHCI structures of haptophytes (*Isochrysis galbana*, PDB 8Z11; *Gephyrocapsa huxleyi*, PDB 9JJ8; and PDB 9UEN) and diatoms. A *B. bigelowii* LHC was assigned to PSI when it was inferred to be an ortholog of an LHC resolved in one of these structures based on our phylogenetic analyses. The other sequences were labeled as NA, which indicates the absence of structural evidence and does not exclude association with PSI. PSII localization was not assigned, because the only haptophyte PSII-LHCII structure reported so far is that of *Chrysotila roscoffensis* (PDB 9KQB).

### Clustering of diel expression profiles of putative light-harvesting antenna genes

Expression profiles were analyzed for the putative light-harvesting antenna genes of the Lhcr, CgLhcr9-homolog, Lhcf and Lhcq subfamilies^50^. Of these genes, those that were rhythmic in both strains (BooteJTK, GammaBH < 0.05) were clustered according to their diel expression profiles. For each gene and strain, replicate-averaged log₂ CPM values at the six time points were converted to Z-scores, and the profiles of the two strains were concatenated into a single profile of 12 values. Because the profiles were standardized within each strain, both strains contributed equally to the distance between genes. Hierarchical clustering of genes was performed in Morpheus (https://software.broadinstitute.org/morpheus) using one minus Pearson correlation as the distance metric and average linkage, and the dendrogram was cut into four clusters.

### Curation of selected functional gene sets

To examine the diel expression profiles of selected cellular functions, gene sets were curated using KEGG Orthology (KO) assignments from eggNOG-mapper and protein family and domain annotations from InterProScan. Chlorophyll *a* biosynthesis genes were identified using enzyme-specific KOs in KEGG map00860, requiring the corresponding InterPro annotation. Cytosolic ribosomal protein (RP) genes were identified using the 79 eukaryotic 40S/60S RP KOs in KEGG BRITE ko03011 or ribosomal-protein FunFam annotations, with confirmation by Pfam or PANTHER signatures. Candidates with unrelated PANTHER annotations or identified as ribosome-biogenesis paralogs were excluded. Genes encoding translation initiation factors (eIFs) and aminoacyl-tRNA synthetases (aaRSs) were selected based on KO assignments supported by consistent InterProScan annotations. Cytosolic and organellar aaRS isoforms were not distinguished.

Genes encoding V-ATPase subunits were identified using the KOs in KEGG module M00160 (V-type ATPase, eukaryotes), requiring the Pfam domain of the corresponding subunit. Candidates lacking this domain were excluded.

A screen of InterProScan and dbCAN annotations was performed to identify candidate peptidoglycan-processing enzymes. Based on eggNOG-mapper, InterProScan, and dbCAN annotations, candidates were then restricted to enzymes predicted to target chemical features characteristic of bacterial peptidoglycan or its degradation products: glycosidic bonds involving N-acetylmuramic acid (MurNAc), MurNAc–L-Ala amide bonds, D-Ala–D-Ala bonds and D,D-cross-links, and stem peptides containing meso-diaminopimelic acid. Sequences lacking conserved catalytic residues or carrying substitutions at these positions were excluded.

## Results

### Nitroplast-bearing and nitroplast-free strains of Braarudosphaera bigelowii

Two strains of *Braarudosphaera bigelowii*, FR-12 (NIES-4441), which harbors a nitroplast (Fig. 1a), and HR19-19, a nitroplast-free strain newly cultivated (Fig. 1b), were used in this study. FR-12 and FR-21 (NIES-4399), the nitroplast-bearing strain used in the original study identifying the nitroplast^8^, have identical 18S rRNA sequences and both belong to type III, which corresponds to *B. bigelowii* sensu stricto^31^. To determine the phylogenetic identity of HR19-19, we retrieved its 18S rRNA sequence from Illumina RNA-seq reads. The 18S rRNA gene sequences of HR19-19 and FR-12 differed by only one nucleotide (99.94% identity), within the range of variation previously reported for type III^31^, supporting that both strains belong to the same 18S rRNA lineage. Although the founding cell of HR19-19 likely harbored a nitroplast, the established culture was nitroplast-free, suggesting that the nitroplast was lost during early cultivation. These strains therefore enabled a comparison of host diel transcription between nitroplast-bearing and nitroplast-free cells within the same type III lineage.

**Fig. 1.**
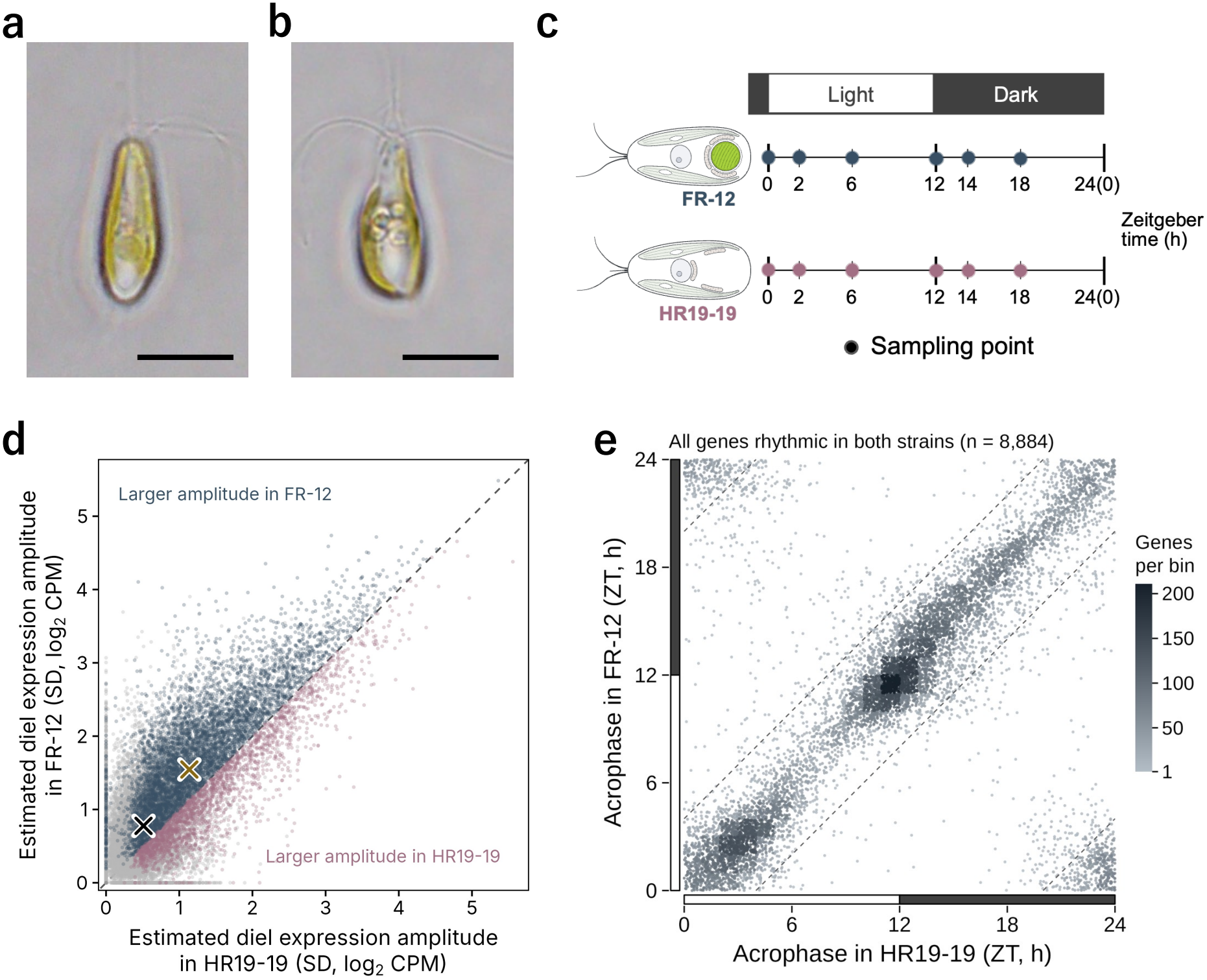
Diel transcriptomes of nitroplast-bearing and nitroplast-free strains of *B. bigelowii*. a,b. Bright-field image of FR-12 (a) and HR19-19 (b). Scale bars represent 10 μm. **c** Sampling scheme for the diel RNA-seq experiment. **d** Estimated amplitude of diel changes in transcript abundance in HR19-19 (x axis) and FR-12 (y axis) for the 25,476 genes retained in both strains; each point is one gene. For each gene and strain, estimates below zero were set to zero, so that genes without detectable diel variation beyond replicate variation lie on the axes (FR-12, n = 1,151; HR19-19, n = 5,120). Genes rhythmic in both strains are coloured by the strain with the larger estimated amplitude (blue, FR-12; mauve, HR19-19); the other genes are grey. Crosses mark the median SD of each strain over all genes (black; FR-12, 0.78; HR19-19, 0.51 log₂ CPM) and over the genes rhythmic in both strains (gold; 1.55 and 1.14). **e** Acrophase of diel expression in HR19-19 (x axis) and FR-12 (y axis) for the 8,884 genes rhythmic in both strains; each point is one gene, shaded by the number of genes in the corresponding 1 h × 1 h bin. Dashed lines mark phase differences of ±4 h between the strains and, because acrophase is a circular variable, continue across the ZT24/ZT0 boundary. White and dark gray bars along the axes indicate the light and dark periods, respectively.

### Similar diel expression phases despite differences in rhythmicity and amplitude

Because FR-12 and HR19-19 were independently isolated and have distinct culture histories, the effects of nitroplast status on diel gene expression cannot be separated from those of genetic background and culture history. Nevertheless, diel expression features shared by the two strains can reveal aspects of the host transcriptional program that are maintained even in the absence of the nitroplast. After filtering low-expression genes, 28,480 and 26,580 genes were retained for diel transcriptome analysis of FR-12 and HR19-19, respectively. Using these genes, we first characterized transcriptome-wide features of diel expression in the two strains. Rhythmicity analysis using BooteJTK^44^ identified 20,600 genes with significant diel rhythmicity in FR-12 (72.3%) and 10,408 in HR19-19 (39.2%). We next compared the amplitude of diel changes in transcript abundance between the two strains. For each gene and strain, we used the between-time-point standard deviation (SD) of log₂ CPM, corrected for within-time-point variance, as a proxy for diel expression amplitude (Materials and Methods). Based on these SDs, 18,437 of the 25,476 genes analyzed in both strains (72.4%) showed smaller estimated diel variation in transcript abundance in HR19-19 than in FR-12 (median SD across all genes, 0.51 versus 0.78 log₂ CPM, respectively; Fig. 1d). This reduction was observed across expression levels (Fig. S2) and among the genes classified as rhythmic in both strains (Fig. 1d). Thus, diel variation in transcript abundance was generally smaller in HR19-19 than in FR-12.

Despite these amplitude differences, most of the 8,884 genes rhythmic in both strains showed similar diel expression phases (Fig. 1e). Phase was estimated as the acrophase, defined as the time at which a fitted 24-h cosine curve reached its maximum (Materials and Methods). Phase differences between strains (HR19-19 minus FR-12) were distributed around zero (interquartile range [IQR], −1.20 to +1.09 h), with a median absolute difference of 1.1 h. Absolute phase differences were ≤2 h for 6,330 genes (71.3%) and ≤4 h for 8,118 genes (91.4%). The remaining 766 genes (8.6%), however, differed in acrophase by more than 4 h, peaking at different times of day in the two strains (Fig. 1e).

### Diel expression patterns of nitroplast-targeted protein genes

We focused on host nuclear genes encoding putative nitroplast-targeted proteins (hereafter, nitroplast-targeted protein genes) and examined their diel expression in the two strains. In the reference transcriptome, we identified 188 such genes (Materials and Methods), each encoding a protein that carried a C-terminal UCYN-A transit peptide (uTP) and was the reciprocal best hit of a protein previously shown by proteomic analysis to be enriched in isolated nitroplasts^8^. Despite the absence of the nitroplast in HR19-19, transcripts of 187 of these genes were retained after low-expression filtering, compared with all 188 genes in FR-12. The only gene excluded in HR19-19 (fr12EVm022364, encoding a 183-amino-acid protein without functional annotation) was also expressed at extremely low levels in FR-12. Significant diel rhythmicity was detected for 182 genes (96.8%) in FR-12 and 173 genes (92.5%) in HR19-19. Thus, the vast majority of nitroplast-targeted protein genes showed diel rhythmicity even in the absence of the nitroplast.

The 168 genes classified as rhythmic in both strains showed even more closely aligned acrophases than the 8,884 genes rhythmic in both strains as a whole (Fig. 2a). The IQR of signed phase differences was −1.12 to +0.27 h, and the median absolute phase difference was 0.76 h. Absolute phase differences were ≤2 h for 151 genes (89.9%) and ≤4 h for all 168 genes (100%) (Fig. 2a). The diel expression profiles of these genes were also highly correlated between the strains: Pearson’s correlation coefficient (*r*) between the profiles of the two strains at the six time points (Materials and Methods) had a median of 0.94 (IQR, 0.90–0.97).

**Fig. 2.**
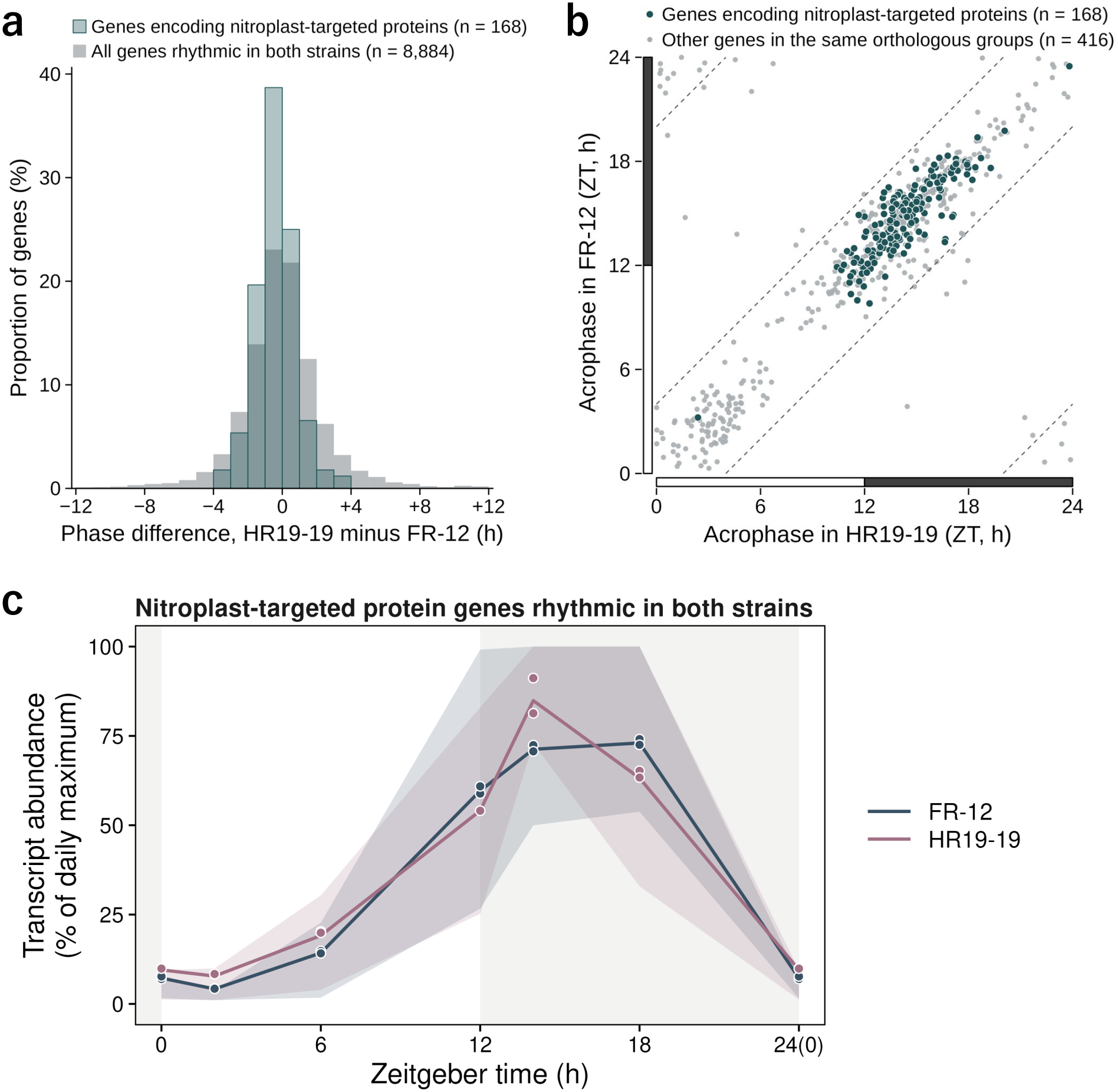
Diel expression characteristics of rhythmically expressed nitroplast-targeted protein genes. **a** Distributions of the phase difference between the strains (acrophase in HR19-19 minus that in FR-12; 1-h bins) for the 168 genes encoding nitroplast-targeted proteins that were rhythmic in both strains (teal, outlined bars) and for all 8,884 genes rhythmic in both strains, including these 168 genes (gray bars). The two histograms are semi-transparent and overlaid, so that the parts in which they overlap appear darker, and each shows the percentage of the genes in the respective set that fall in each bin. Negative values indicate an earlier acrophase in HR19-19. **b** Acrophase of diel expression in HR19-19 (x axis) and FR-12 (y axis) for the 168 genes encoding nitroplast-targeted proteins that were rhythmic in both strains (teal) and for the 416 other genes rhythmic in both strains that belonged to the same eggNOG orthologous groups (root level) as these genes (gray); each point is one gene. Dashed lines mark phase differences of ±4 h between the strains and, because acrophase is a circular variable, continue across the ZT24/ZT0 boundary. White and dark gray bars along the axes indicate the light and dark periods, respectively. **c** Mean diel expression profiles of the 168 genes encoding nitroplast-targeted proteins. For each gene, log₂ CPM values were expressed relative to the daily maximum of the same strain, that is, the highest of the six replicate-averaged values, and converted to percentages. Lines show the mean of the replicate-averaged values across genes, points show the corresponding means for each biological replicate (in HR19-19, a single library at ZT12), and shaded bands show the interquartile range across genes; blue, FR-12; mauve, HR19-19. Values at ZT0 are repeated at ZT24, and gray shading indicates the dark period.

These 168 genes showed a characteristic diel expression profile in both strains. Their acrophases were concentrated around the light-to-dark transition and in the first half of the dark period (Fig. 2b). In FR-12, 158 genes (94.0%) had acrophases between ZT10 and ZT18, as did 160 genes (95.2%) in HR19-19. In both strains, these genes also showed large diel amplitudes and a clear on–off pattern of expression over the diel cycle (Fig. 2c). The median between-time-point SD was 2.66 log₂ CPM in FR-12 and 2.22 log₂ CPM in HR19-19, compared with 1.55 and 1.14 log₂ CPM, respectively, for all 8,884 genes rhythmic in both strains. At ZT0 and ZT2, transcript abundance fell to a median of 2.7% (IQR, 1.6–7.1%) and 1.9% (IQR, 1.0–3.7%) of the daily maximum, respectively, in FR-12 and to 3.4% (IQR, 1.2–9.4%) and 3.0% (IQR, 1.1–9.9%) in HR19-19, whereas it remained relatively high at ZT12, ZT14, and ZT18 (medians, 65.5–89.3% of the daily maximum in FR-12 and 54.2–100% in HR19-19).

To examine whether these features of diel expression could be attributed to the protein families to which these genes belong, we used as a comparison set the genes that belonged to the same eggNOG orthologous groups as these genes but were not classified as nitroplast-targeted protein genes. Significant diel rhythmicity was detected for 642 of the 750 genes of the comparison set retained after low-expression filtering in FR-12 (85.6%) and for 439 of the 734 retained in HR19-19 (59.8%). Among the 416 genes of the comparison set that were rhythmic in both strains, 232 (55.8%) in FR-12 and 227 (54.6%) in HR19-19 had acrophases between ZT10 and ZT18 (Fig. 2b), and the median between-time-point SD was 1.90 log₂ CPM in FR-12 and 1.47 log₂ CPM in HR19-19. Thus, the high proportion of rhythmic genes, the concentration of acrophases between ZT10 and ZT18, and the large diel amplitude were all more pronounced among nitroplast-targeted protein genes than among other members of the same orthologous groups.

### Shared and distinct features of diel expression across host cellular functions

To characterize and compare host diel expression patterns at the functional level, we first grouped rhythmic genes by peak expression time in each strain and performed Gene Ontology (GO) enrichment analysis. A total of 715 GO terms were significantly enriched in the peak-timing clusters in FR-12 and 286 in HR19-19, with 162 shared between the strains (Fig. 3a and b; Tables S5 and S6). We assigned the terms enriched in each strain to functional categories according to their positions in the GO hierarchy (Materials and Methods) and compared the 14 categories represented by at least three enriched terms in both strains (Fig. 3c). In both strains, the terms of each category were concentrated in a limited part of the diel cycle, and the categories followed the same temporal order: translation, photosynthesis, and amino acid metabolism around dawn; the endoplasmic reticulum and Golgi apparatus, the endosomal–lysosomal system, and proteolysis during the light period; DNA replication, DNA repair, chromatin organization, and the cell cycle around the light-to-dark transition; and tRNA processing, RNA modification, and ribosome biogenesis from the middle of the dark period to dawn. Thus, the temporal organization of major cellular functions was broadly similar between FR-12 and HR19-19, two independently isolated strains that differ in nitroplast status. We then examined the diel expression patterns in greater detail, focusing on selected functions related to cellular nitrogen use and acquisition.

**Fig. 3.**
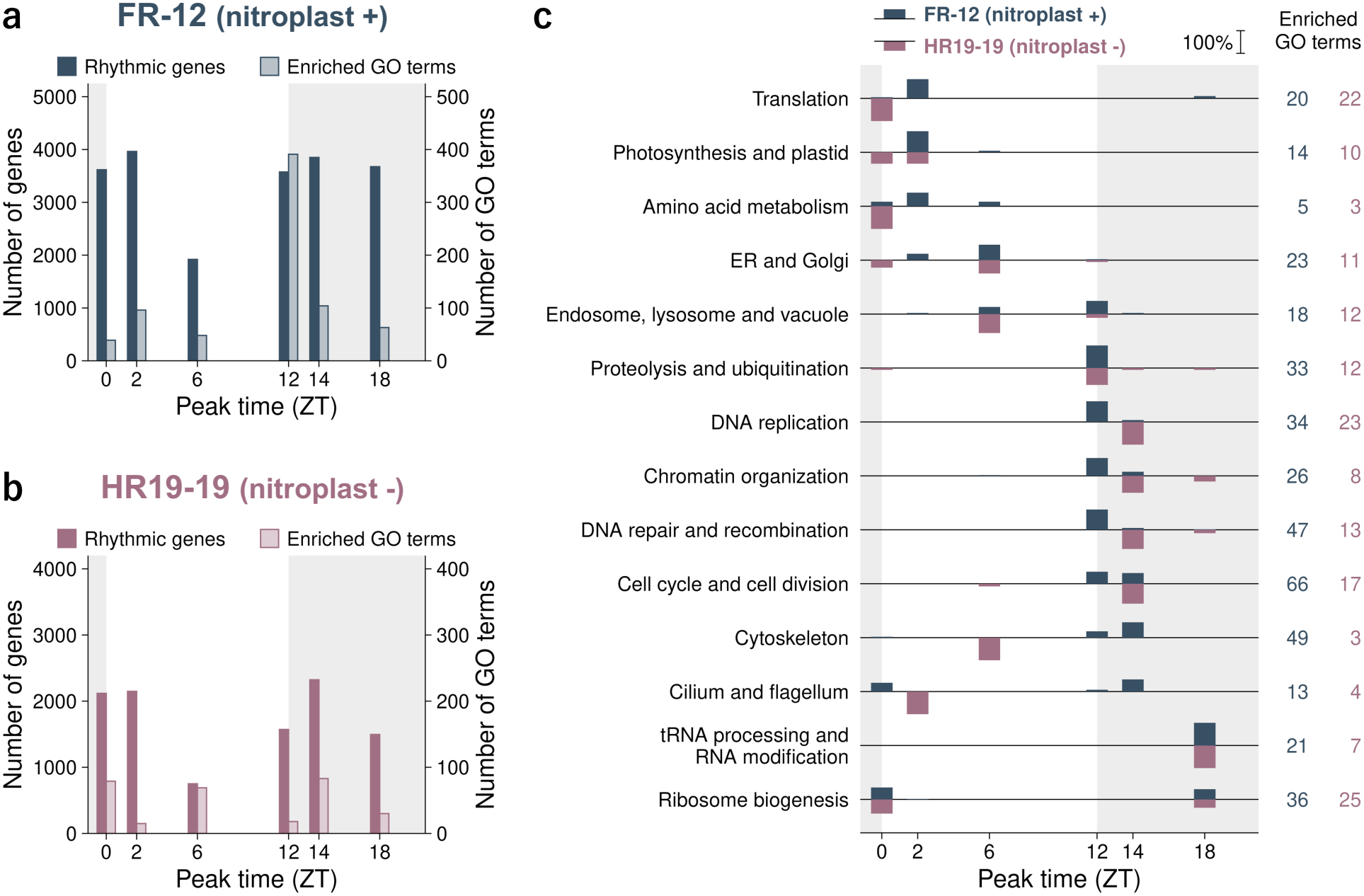
Overview of GO enrichment analysis of peak-timing clusters. a,b. Numbers of rhythmic genes and enriched GO terms in the six peak-timing clusters in FR-12 (a) and HR19-19 (b). In each pair of bars, the left, solid bar shows the number of rhythmic genes assigned to the cluster (left axis), and the right, pale bar shows the number of GO terms significantly enriched in it (right axis). For each gene, peak time was defined as the sampled time point at which replicate-averaged log₂ CPM was highest. Gray shading indicates the dark period. **c** Peak-timing clusters in which the GO terms of each functional category were enriched. The 14 categories with at least three enriched terms in both strains are shown. For each category, bars show the percentage of its enriched terms in each peak-timing cluster, above the line for FR-12 and below the line for HR19-19 (scale bar, 100%); a term enriched in two clusters was counted in both. Numbers on the right give the number of enriched terms in each category (left, FR-12; right, HR19-19). Gray shading indicates the dark period.

### Photosynthetic apparatus

The photosynthetic apparatus represents a major nitrogen investment^51^, and the nitroplast supplies fixed nitrogen to the host^7^. We therefore compared the diel expression patterns of photosynthesis-related genes between FR-12 and HR19-19 to identify shared and distinct features.

In both strains, the ZT2 cluster was significantly enriched for GO terms associated with the structure of the photosynthetic apparatus (chloroplast thylakoid membrane [GO:0009535] and thylakoid lumen [GO:0031977]), pigment binding (chlorophyll binding [GO:0016168]), and membrane maintenance (plastoglobule [GO:0010287]) (Fig. 4; Tables S5 and S6). Genes associated with these terms included those whose transcript abundance increased during the dark period before lights-on and peaked at ZT2, resembling dawn-anticipating expression reported in other microalgae^23,52^. In contrast, light harvesting (GO:0009765) showed different enrichment patterns, with significant enrichment at ZT2 and ZT6 in FR-12 but only at ZT0 in HR19-19 (Fig. 4).

**Fig. 4.**
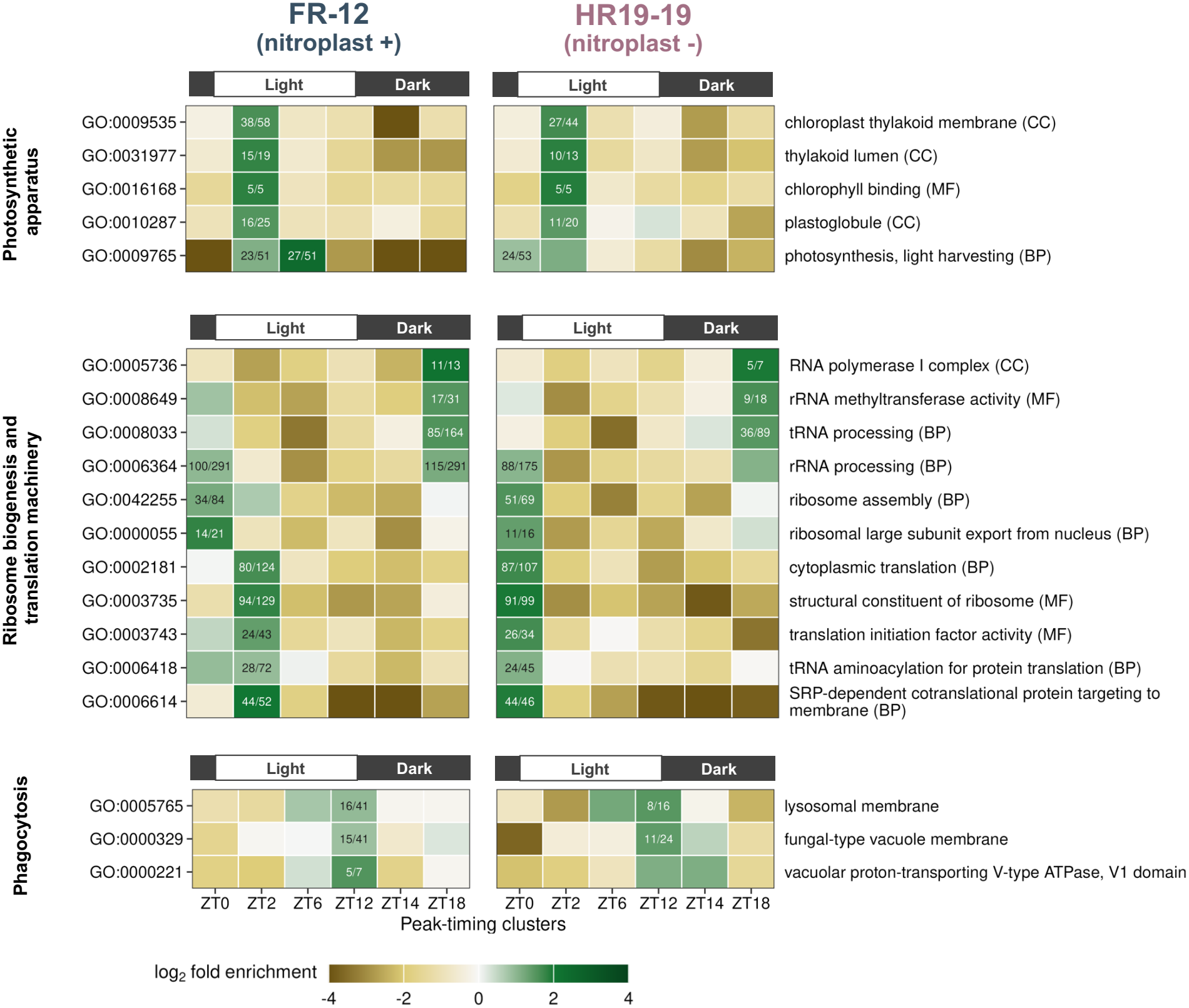
GO term enrichment across peak-timing clusters. Heatmaps showing selected GO terms associated with the cellular functions described in the Results, grouped by function. Because of the large number of significantly enriched GO terms, particularly those related to ribosome biogenesis and the translation machinery, only a subset is shown; the complete lists, including terms that are mentioned in the text but not shown here, are provided in Tables S5 and S6. Columns represent the six peak-timing clusters in FR-12 and HR19-19. Colors indicate log₂ fold enrichment relative to the rhythmic genes in each strain, calculated as log₂[(observed + 0.5)/(expected + 0.5)] and displayed on a shared scale from −4 to +4. Numbers (X/Y) are shown only for significantly enriched terms. X indicates the number of genes annotated to the term in the corresponding cluster, and Y the total number of rhythmic genes annotated to that term in the strain.

To examine this difference at the gene level, we identified 69 candidate light-harvesting complex (LHC) sequences in *B. bigelowii* and classified them into six subfamilies: Lhcr, Lhcq, Lhcz, Lhcf, CgLhcr9-homolog, and Lhcx (Fig. S3). Of the 51 LHC genes rhythmic in both strains, nine belonged to the Lhcx subfamily. All nine showed similar diel expression patterns in both strains, with transcript abundance increasing after lights-on, peaking at ZT2, and subsequently declining (Fig. 5). Lhcx proteins are involved in photoprotection in other microalgae, although this function has not been directly demonstrated in haptophytes^50,53^.

**Fig. 5.**
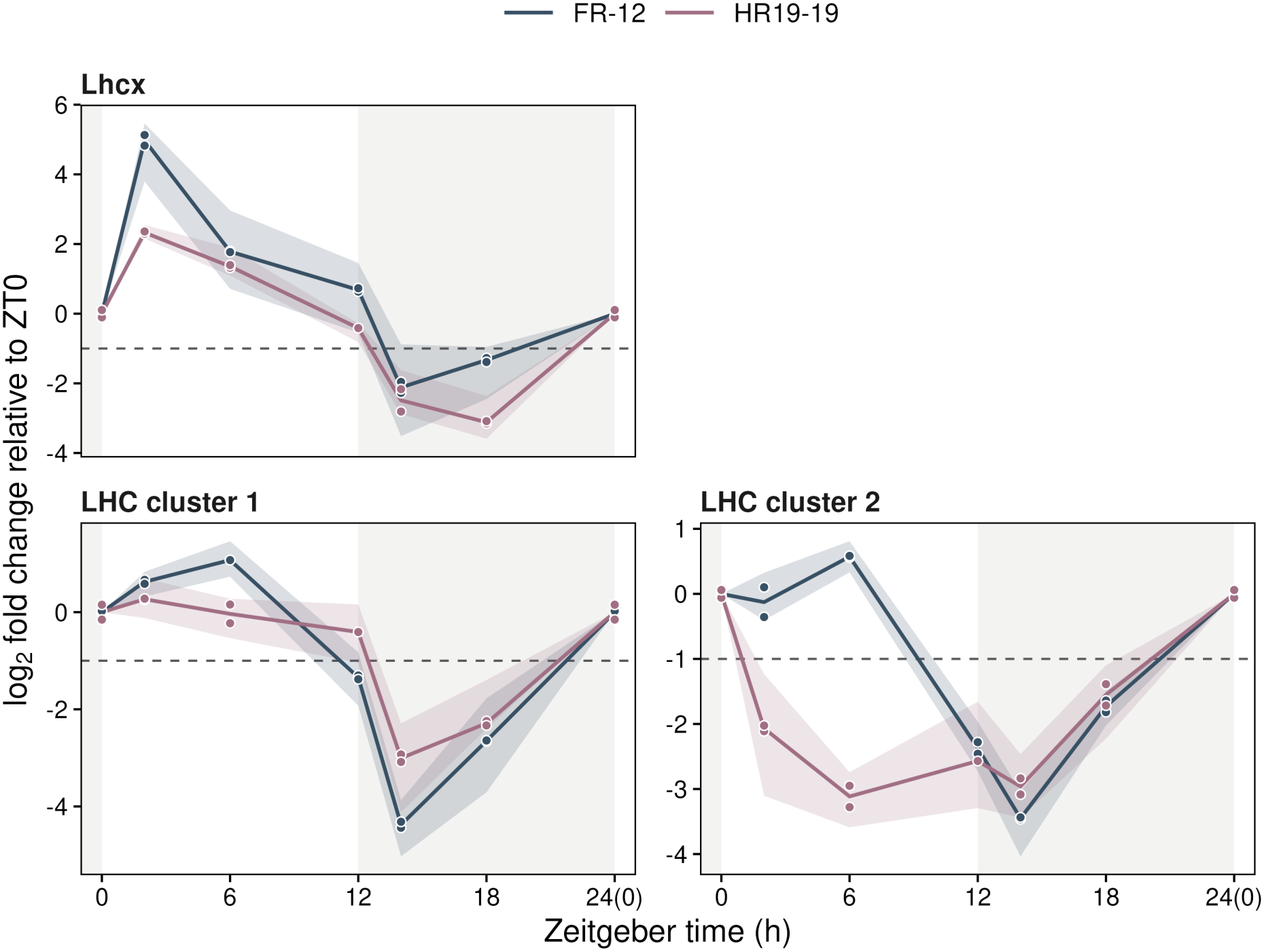
Diel expression profiles of Lhcx genes and putative light-harvesting antenna gene clusters. Mean diel expression profiles in FR-12 and HR19-19 of Lhcx genes (n = 9) and of genes in clusters 1 (n = 15: three Lhcf, eleven Lhcq and one Lhcr) and 2 (n = 14: six Lhcf, two Lhcq, five Lhcr and one CgLhcr9-homolog) of Fig. S4. For each gene, log₂ CPM values were expressed relative to the mean of the two ZT0 libraries of the same strain. Lines show the mean of the replicate-averaged values across genes in each group, points show the corresponding means for each biological replicate (in HR19-19, a single library at ZT12), and shaded bands show the interquartile range across genes; the dashed line marks half of the ZT0 level; blue, FR-12; mauve, HR19-19. Values at ZT0 are repeated at ZT24, and gray shading indicates the dark period.

In contrast, some genes of the Lhcr, Lhcf, Lhcq, and CgLhcr9-homolog subfamilies showed different diel expression patterns between strains. These genes are inferred to encode light-harvesting antenna proteins based on the roles of their homologs in other microalgae^50^. We hierarchically clustered the putative light-harvesting antenna genes that were rhythmic in both strains based on their combined diel expression profiles (Fig. S4; Table S8). In the two largest clusters, clusters 1 and 2, transcript abundance increased during the dark period before lights-on in both strains (Fig. 5 and Fig. S4). Differences between strains emerged after dawn. Of the 15 genes in cluster 1, 13 increased in transcript abundance toward a peak at ZT6 in FR-12, whereas nine of these 13 genes peaked at ZT0 or ZT2 and declined slightly by ZT6 in HR19-19. The difference was more pronounced in cluster 2. All 14 genes in this cluster peaked at ZT6 in FR-12, whereas 13 peaked at ZT0 in HR19-19. In HR19-19, the transcript abundance of all 13 genes declined to half or less of their respective ZT0 levels by ZT6 (Fig. 5). A similar difference was observed among chlorophyll-biosynthesis genes (Fig. S5; Table S9). Of the ten genes rhythmic in both strains and peaking at ZT0 in HR19-19, six maintained most of their ZT0 transcript abundance (at least 82%) at ZT6 in FR-12 but declined to half or less of their ZT0 abundance by ZT6 in HR19-19. Overall, eight of the ten genes showed this decline in HR19-19.

Thus, genes associated with the thylakoid structure and membrane maintenance, as well as the putatively photoprotective Lhcx genes, showed similar diel expression patterns in both strains. For subsets of putative light-harvesting antenna and chlorophyll-biosynthesis genes, transcript abundance began to increase during the dark period before lights-on in both strains. After lights-on, however, their transcript abundance remained elevated or continued to increase in FR-12, whereas it declined in HR19-19.

### Ribosome biogenesis and translation machinery

In phytoplankton, protein constitutes the major intracellular nitrogen pool^54^, and ribosomes, which are among the most abundant macromolecular complexes in growing cells and are rich in nitrogen in both their protein and RNA components, are themselves a substantial nitrogen investment^55^. We next examined the diel expression patterns of genes involved in ribosome biogenesis and translation. In both strains, the ZT18 cluster was significantly enriched for terms associated with rRNA synthesis and modification, including RNA polymerase I complex (GO:0005736) and rRNA methyltransferase activity (GO:0008649) (Fig. 4; Tables S5 and S6). tRNA processing (GO:0008033) was also enriched in this cluster. At ZT0, both strains showed significant enrichment of rRNA processing (GO:0006364), ribosome assembly (GO:0042255), and ribosomal large subunit export from nucleus (GO:0000055) (Fig. 4; Tables S5 and S6). These results indicate a shared temporal organization of transcription associated with successive stages of ribosome biogenesis, from rRNA synthesis and modification in the middle of the dark period to rRNA processing, ribosome assembly, and nuclear export around dawn.

The strains differed in the timing of expression of genes associated with cytosolic ribosomes and translation (Fig. 4; Tables S5 and S6). GO terms including structural constituent of ribosome (GO:0003735), cytosolic large and small ribosomal subunits (GO:0022625 and GO:0022627), cytoplasmic translation (GO:0002181), translation initiation (GO:0006413), translation initiation factor activity (GO:0003743), and tRNA aminoacylation for protein translation (GO:0006418) were enriched at ZT2 in FR-12 but at ZT0 in HR19-19. SRP-dependent cotranslational protein targeting to membrane (GO:0006614) showed the same difference. Thus, although ribosome biogenesis-related terms followed a similar temporal sequence in both strains, translation-related terms were associated with different peak expression timing.

To examine this difference in detail, 74 genes encoding cytosolic ribosomal proteins (RPs), representing 69 of the 79 canonical eukaryotic cytosolic RPs, were identified using KEGG orthology and protein domain annotations (Table S10). All 74 genes were significantly rhythmic in FR-12, and 73 were rhythmic in HR19-19. Their transcript abundance varied substantially over the diel cycle, with median peak-to-trough ratios of 13.7-fold (interquartile range [IQR], 11.7–17.2) in FR-12 and 14.4-fold (IQR, 10.6–21.9) in HR19-19. In both strains, the transcript level of every rhythmic RP gene at its trough was less than half of that at its peak.

Among the 73 RP genes rhythmic in both strains, all peaked at ZT0 in HR19-19, whereas 69 peaked at ZT2 and four at ZT0 in FR-12. The difference was particularly evident between ZT0 and ZT2 (Fig. 6). In HR19-19, transcript abundance decreased by at least half between ZT0 and ZT2 in 70 of the 73 genes. In FR-12, no gene showed such a decrease: transcript abundance increased in 69 genes and decreased only slightly (by less than 30%) in the remaining four. In contrast, the two strains showed similar relative transcript abundance at ZT18, with median values of 25% and 22% of their respective daily maxima in FR-12 and HR19-19. Thus, peak timing primarily reflected the persistence of elevated RP transcript abundance after dawn in FR-12 rather than a shift of the entire diel expression profile (Fig. 6).

**Fig. 6.**
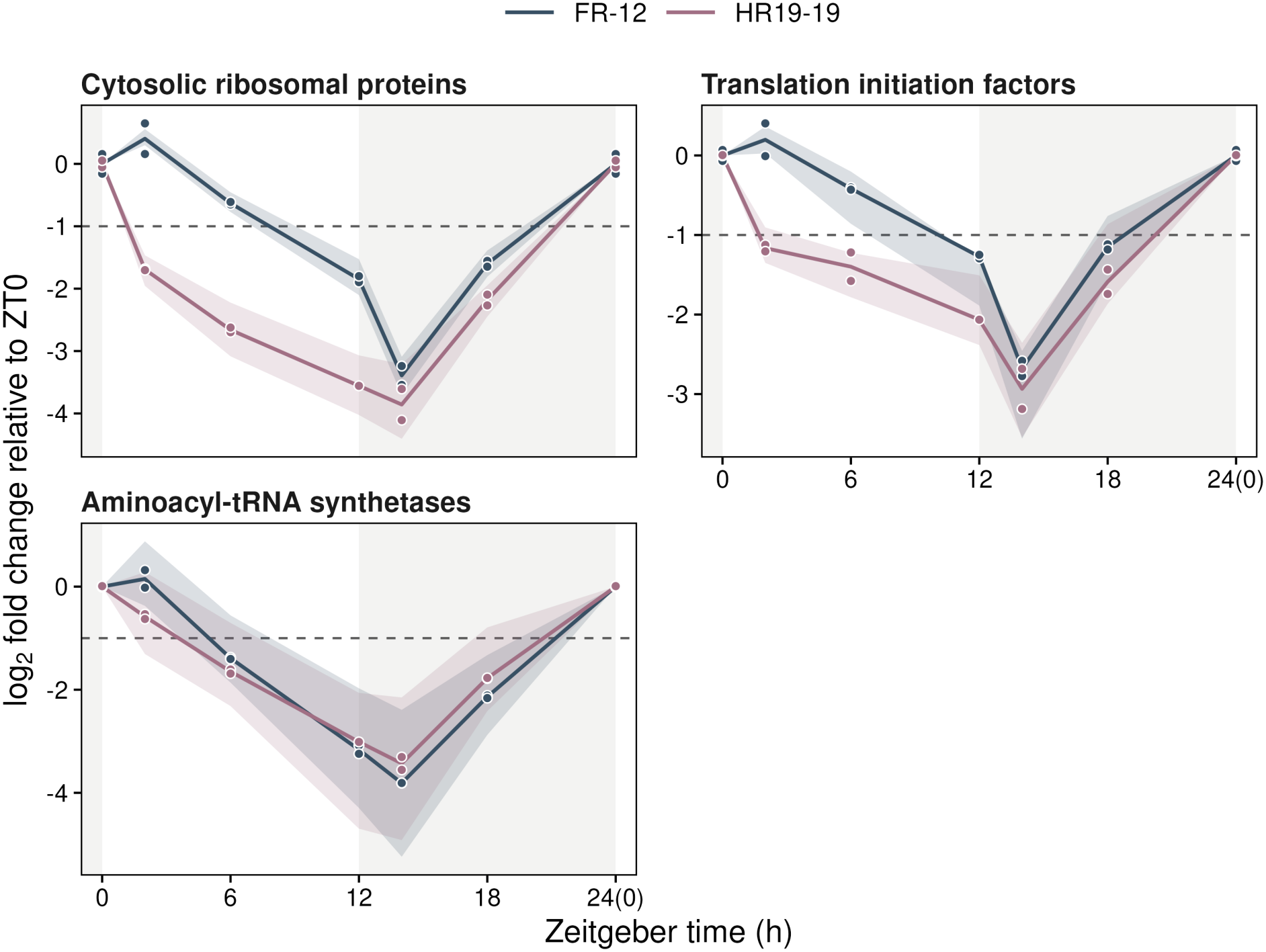
Post-dawn persistence of transcripts for the translation machinery in FR-12. Mean diel expression profiles of genes encoding cytosolic ribosomal proteins, translation initiation factors, and aminoacyl-tRNA synthetases in FR-12 and HR19-19. Only genes that were rhythmic in both strains are included. For each gene, log₂ CPM values were expressed relative to the mean of the two ZT0 libraries of the same strain. Lines show the mean of the replicate-averaged values across genes in each group, points show the corresponding means for each biological replicate (in HR19-19, a single library at ZT12), and shaded bands show the interquartile range across genes; the dashed line marks half of the ZT0 level; blue, FR-12; mauve, HR19-19. Values at ZT0 are repeated at ZT24, and gray shading indicates the dark period.

Similar differences were observed for genes encoding translation initiation factors (eIFs) and aminoacyl-tRNA synthetases (aaRSs) (Fig. 6; Table S10). Between ZT0 and ZT2, transcript abundance decreased to half or less in 14 of the 20 eIF genes rhythmic in both strains in HR19-19, whereas none showed such a decrease in FR-12 (median log₂ fold change, −1.24 versus +0.23, respectively). The aaRS genes showed a smaller difference in the same direction (median log₂ fold change, −0.77 versus +0.10). Together with the RP genes, these genes accounted for most of the genes associated with the translation-related GO terms enriched at ZT0 in HR19-19 and ZT2 in FR-12.

These results show that the two strains share a similar temporal organization of ribosome biogenesis-related transcription, whereas the expression patterns of genes encoding cytosolic RPs and other proteins directly involved in translation differ after dawn. This post-dawn difference parallels that observed for subsets of putative light-harvesting antenna and chlorophyll-biosynthesis genes: in each case, transcript abundance remained elevated or continued to increase after lights-on in FR-12, whereas it declined in HR19-19.

### Phagocytosis

*B. bigelowii* has been shown to graze on bacteria, and this mode of nutrition may complement nitroplast-derived nitrogen supply in meeting cellular nitrogen demands^18^. We therefore compared the diel expression patterns of genes associated with prey uptake and digestion between FR-12 and HR19-19. GO enrichment analysis revealed that several vacuolar and lysosomal terms were enriched around the light-to-dark transition in both strains (Fig. 4; Tables S5 and S6). In FR-12, the ZT12 cluster was significantly enriched for terms associated with lysosomes (lysosome organization [GO:0007040] and lysosomal membrane [GO:0005765]), the vacuolar membrane (fungal-type vacuole membrane [GO:0000329]), endocytosis (clathrin-coated pit [GO:0005905] and endocytic vesicle membrane [GO:0030666]), vesicle-mediated transport (GO:0016192), and vacuolar acidification (vacuolar acidification [GO:0007035] and vacuolar proton-transporting V-type ATPase, V1 domain [GO:0000221]). In HR19-19, lysosomal membrane [GO:0005765], fungal-type vacuole membrane [GO:0000329], and vesicle [GO:0031982] were also enriched at ZT12. Several of these terms are associated with the vacuolar H⁺-ATPase (V-ATPase), which facilitates prey digestion by acidifying phagocytic compartments. Increased expression of genes encoding V-ATPase subunits during feeding has been reported in other phagotrophic protists^56,57^. We therefore examined the diel expression patterns of individual V-ATPase subunit genes. Of the 19 genes identified, which together encoded all 13 core subunits of the eukaryotic V-ATPase, ten were rhythmic in both strains. These ten genes encoded eight different subunits (A, B, C, D, E, and G of the V1 sector; a and c of the V0 sector). In both strains, transcript abundance of all ten genes was lowest at ZT0 or ZT2 and increased over the light period, reaching at least 92% of the daily maximum by ZT12 (Fig. 7). Thus, the enrichment of V-ATPase-related terms did not reflect paralogs of a single subunit. Rather, genes encoding multiple components of the proton pump responsible for vacuolar acidification showed coordinated increases in transcript abundance toward the light-to-dark transition in both strains.

**Fig. 7.**
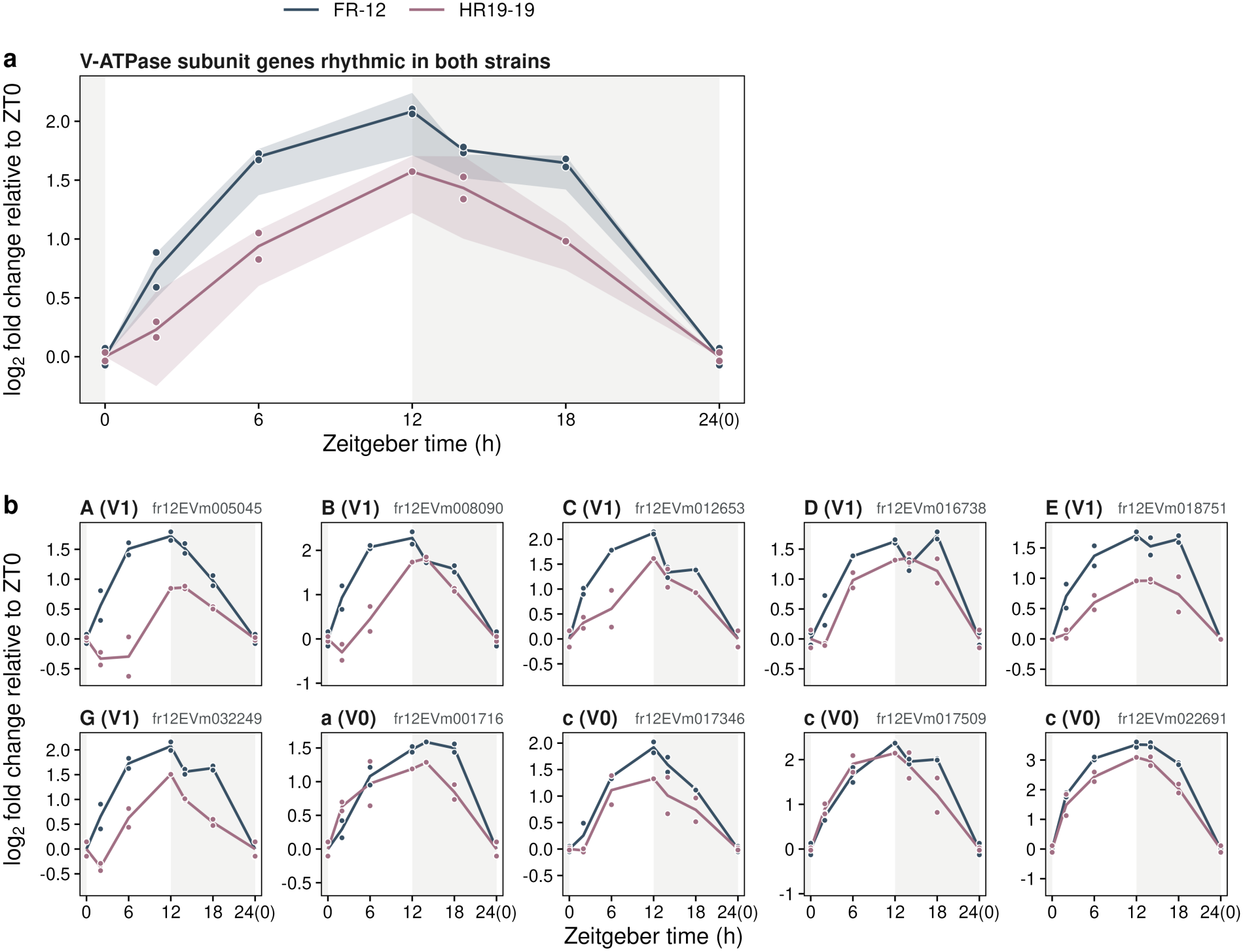
Diel expression of V-ATPase subunit genes rhythmic in both FR-12 and HR19-19. **a** Mean diel expression profiles of the ten V-ATPase subunit genes that were rhythmic in both strains. For each gene, log₂ CPM values were expressed relative to the mean of the two ZT0 libraries of the same strain. Lines show the mean of the replicate-averaged values across genes, points show the corresponding means for each biological replicate (in HR19-19, a single library at ZT12), and shaded bands show the interquartile range across genes. **b** Profiles of the individual genes, labeled with the encoded subunit, its sector (V1 or V0), and the gene ID; values are expressed as in **a**. Lines connect replicate means and points show individual biological replicates. Blue, FR-12; mauve, HR19-19. Values at ZT0 are repeated at ZT24, and gray shading indicates the dark period.

To examine genes potentially involved in bacterial digestion, we searched the *B. bigelowii* transcriptome for candidate enzymes involved in peptidoglycan (PG) degradation and processing (Materials and Methods). Seven candidates were retained after excluding two sequences lacking conserved catalytic residues. These included one MltB/Slt35-type lytic transglycosylase, three Amidase_2-type amidases, two PBP4/S13-type D,D-peptidases, and one DdpX-type D-Ala–D-Ala dipeptidase. These enzymes are predicted to act on bonds or metabolites characteristic of bacterial PG^58^.

Six of the seven candidates passed the low-expression filter in both strains, whereas DdpX passed the filter only in FR-12. All retained candidates were significantly rhythmic except one PBP4 gene in HR19-19. Every rhythmic candidate peaked at ZT12, ZT14, or ZT18, corresponding to the onset and middle of the dark period (Fig. 8). In FR-12, DdpX transcripts were detected only at these three time points. DdpX acts on free D,D-dipeptides, including D-Ala–D-Ala released during bacterial PG turnover^59^, and may therefore participate in processing products of bacterial digestion. In FR-12, however, some of these enzymes could also contribute to the maintenance or remodeling of the nitroplast’s PG-containing envelope^6,25^.

**Fig. 8.**
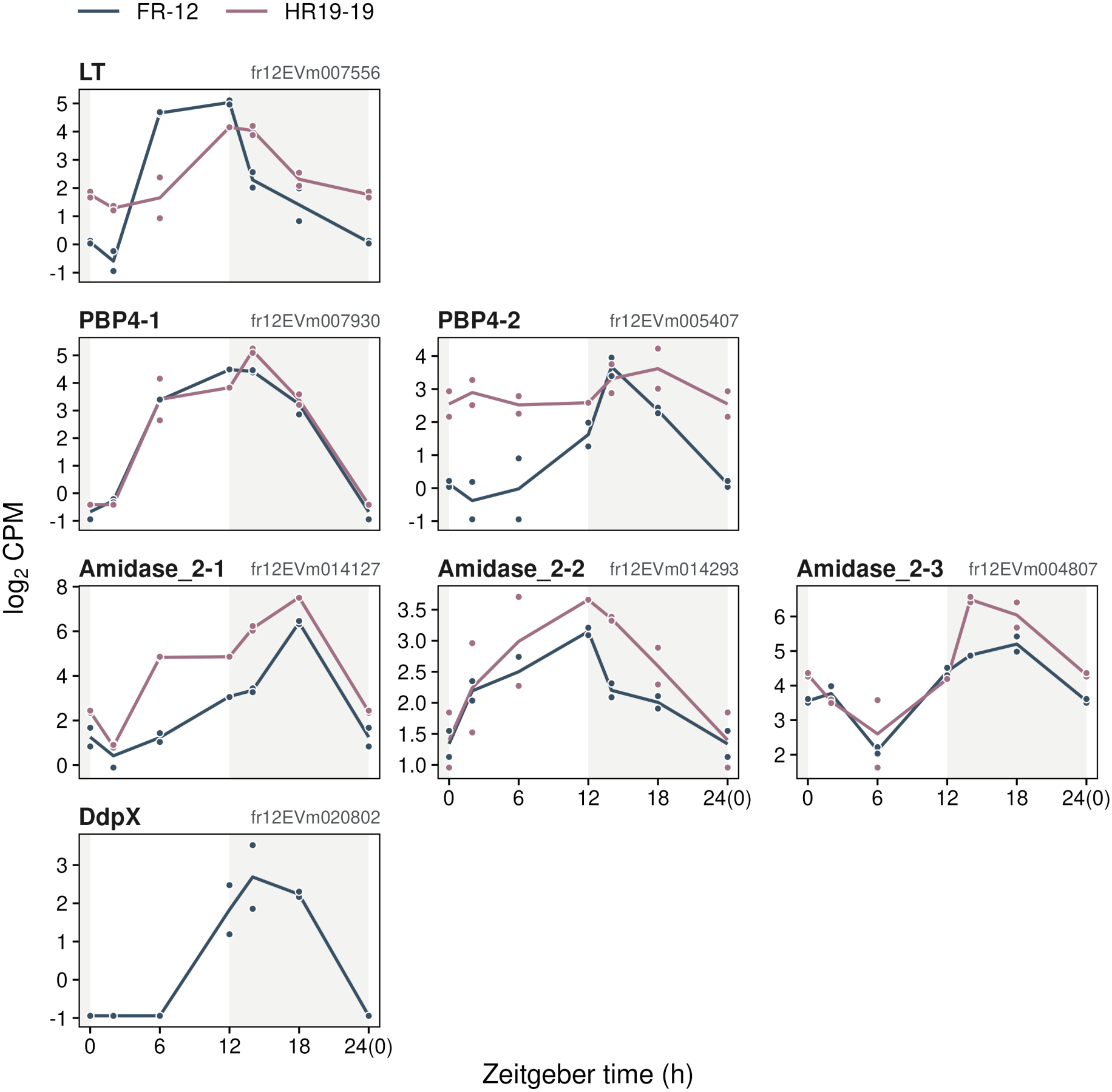
Diel expression of candidate peptidoglycan-processing enzymes in FR-12 and HR19-19. Diel expression profiles (log₂ CPM) of the seven candidate PG enzymes: one MltB/Slt35-type lytic transglycosylase (LT), two PBP4/S13-type D,D-peptidases (PBP4-1 and PBP4-2), three Amidase_2-type N-acetylmuramoyl-L-alanine amidases (Amidase_2-1 to Amidase_2-3) and one DdpX-type D-Ala–D-Ala dipeptidase (DdpX). Lines connect replicate means and points show individual biological replicates (in HR19-19, a single library at ZT12); blue, FR-12; mauve, HR19-19. DdpX did not pass the low-expression filter in HR19-19 and is shown for FR-12 only; its values at ZT0, ZT2 and ZT6 in FR-12 correspond to zero counts (the floor value of log₂ CPM). Values at ZT0 are repeated at ZT24, and gray shading indicates the dark period.

These results show broadly shared diel expression patterns of genes associated with vacuolar acidification and bacterial PG processing, with expression peaks concentrated around the light-to-dark transition and during the dark period. These expression patterns in both strains are consistent with previous observations of nocturnal grazing activity in the nitroplast-bearing strain FR-21^18^.

## Discussion

In this study, we investigated how *B. bigelowii* integrates the functions of the nitroplast into its own diel cellular activities by comparing host nuclear gene expression between nitroplast-bearing and nitroplast-free strains. Our results suggest that the functional integration of the nitroplast involves two aspects of host gene regulation: a diel transcriptional program maintained irrespective of nitroplast presence, and modulation of the duration of diel expression potentially associated with nitroplast-derived nitrogen supply. These features were particularly evident in genes encoding putative nitroplast-targeted proteins and genes associated with nitrogen-demanding cellular processes.

The import of host-encoded proteins into an organelle allows the host to contribute directly to processes within the organelle. How the expression of genes encoding these proteins is regulated is therefore an important aspect of organelle integration. In *B. bigelowii*, nearly all of the 188 nitroplast-targeted protein genes examined were expressed even in nitroplast-free HR19-19, with 173 exhibiting significant diel rhythmicity. The 168 genes rhythmic in both strains showed closely aligned acrophases and highly correlated diel expression profiles (Fig. 2). These results suggest that the timing of expression of nitroplast-targeted protein genes is embedded in the host’s diel transcriptional program and does not require the presence of the nitroplast. However, modulation of transcript abundance or post-transcriptional regulation in response to nitroplast status cannot be excluded.

Nitroplast-targeted protein genes also showed a distinctive diel expression pattern shared by the two strains. Among the genes rhythmic in both strains, at least 94% had acrophases between ZT10 and ZT18, with transcript abundance declining to a median of approximately 2–3% of the daily maximum at ZT0 and ZT2 (Fig. 2b and c). In contrast, only approximately 55% of the comparison genes belonging to the same eggNOG orthologous groups had acrophases within this window, and their diel expression amplitudes were smaller. These differences suggest that nitroplast-targeted protein genes are subject to shared temporal regulation associated with their targeting to the nitroplast, in addition to regulation associated with their individual functions.

A recent cryo-electron tomography study reported diel remodeling of the host-derived layers surrounding the nitroplast^60^. These layers were continuous at night and shortly after dawn but became locally discontinuous during the middle of the light period, when vesicles accumulated at the nitroplast–host interface^60^. These observations suggest that access to the nitroplast may be temporally regulated. The distinctive diel expression patterns of nitroplast-targeted protein genes may therefore be related to the timing of protein delivery to the nitroplast. However, when and how these proteins cross the interface remain unknown.

Genes associated with the translation machinery also showed distinctive diel expression patterns. Nearly all identified cytosolic ribosomal protein (RP) genes were rhythmic in both strains, and the median peak-to-trough ratio of their transcript abundance exceeded tenfold in each strain. This variation is much larger than that reported for the green alga *Chlamydomonas reinhardtii* grown under light–dark cycles^23,24^, in which the abundance of many cytosolic RP transcripts did not fall below half of their maximum levels. In both strains, transcripts of RP genes and other translation-related genes increased during the dark period and were abundant around dawn (Fig. 6), in sequence with ribosome-biogenesis genes, whose expression peaked from the middle of the dark period to dawn (Fig. 4). This shared expression pattern is consistent with transcriptional preparation for protein synthesis during the light period, when nitrogen fixation by the nitroplast predominantly occurs^12^. Thus, even in the absence of the nitroplast, the host retains a diel transcriptional program suited to the timing of nitroplast-derived nitrogen supply.

After dawn, however, the expression patterns diverged between the two strains. Transcripts encoding cytosolic RPs and other components of the translation machinery remained elevated or increased further in FR-12 but declined rapidly in HR19-19 (Fig. 6). Similar differences were observed for subsets of putative light-harvesting antenna and chlorophyll-biosynthesis genes (Fig. 5 and Fig. S5). In contrast, the putatively photoprotective Lhcx genes showed similar diel expression profiles in both strains (Fig. 5), suggesting that these differences do not simply reflect a general difference in the transcriptional response to light.

The photosynthetic apparatus and translation machinery represent substantial cellular nitrogen investments^51,54,55^, and the expression of genes associated with these functions decreases under nitrogen deprivation in microalgae^61–64^. Nitroplast-derived nitrogen may therefore help sustain the expression of these genes during the light period in FR-12, whereas HR19-19 may experience an imbalance between nitrogen supply and biosynthetic demand.

We therefore propose a model in which nitrogen-dependent modulation is superimposed on a shared host diel transcriptional program. In this model, the host diel program prepares the biosynthetic machinery before dawn, while cellular nitrogen availability influences the duration of elevated transcript abundance after dawn. However, because intracellular nitrogen status was not directly assessed, the observed expression patterns do not establish nitrogen limitation in HR19-19.

Phagotrophy has been estimated to meet part of the cellular nitrogen demand in *B. bigelowii* even in the presence of the nitroplast^18^ and may play a greater role in nitrogen acquisition in HR19-19. Nevertheless, genes potentially involved in prey digestion showed similar diel expression patterns in both strains. Transcripts encoding multiple V-ATPase subunits increased toward lights-off (Fig. 7), while rhythmic genes encoding putative bacterial peptidoglycan-processing enzymes peaked around the light-to-dark transition or during the dark period (Fig. 8). The period of elevated transcript abundance was not clearly extended in HR19-19.

These expression patterns are consistent with nocturnal bacterial grazing and the presence of acidic intracellular compartments reported in FR-21^18^. Such temporal organization may not be universal among mixotrophic haptophytes, as V-ATPase-related genes in *Prymnesium parvum* showed no significant differences in expression between light and dark conditions^65^. Our findings suggest that transcriptional preparation for nocturnal prey digestion is part of the shared diel program of *B. bigelowii*, irrespective of nitroplast presence. However, because these genes are not specific to phagotrophy, their expression patterns alone cannot establish changes in grazing activity or nitrogen acquisition.

Differences between the two strains were also evident at the transcriptome-wide level. Although the expression phases of genes rhythmic in both strains were broadly similar (Fig. 1e), HR19-19 showed a lower proportion of rhythmic genes and generally smaller estimated diel expression amplitudes than FR-12 (Fig. 1d). The smaller amplitudes may partly account for the lower detection of significant rhythmicity in HR19-19. Nutrient availability can influence diel gene expression^66,67^, as demonstrated by the reduced proportion of genes showing significant day–night differences under iron limitation in the diatom *Thalassiosira pseudonana*^68^. Nitroplast-derived nitrogen may similarly influence the amplitude of diel gene expression across the host transcriptome. In addition, the 766 genes with acrophase differences exceeding 4 h and genes classified as rhythmic in only one strain may provide further clues to host regulatory responses associated with the nitroplast.

Because FR-12 and HR19-19 were independently isolated, the effects of nitroplast status cannot be separated from those of genetic background or culture history. Comparisons of nitroplast-bearing and nitroplast-free cells within the same genetic background would help test the regulatory model proposed here and clarify the contribution of the nitroplast to host diel gene expression.

In conclusion, our findings suggest that *B. bigelowii* integrates the functions of the nitroplast into its cellular activities within a diel transcriptional framework shared by the nitroplast-bearing and nitroplast-free strains. The distinctive diel expression patterns of nitroplast-targeted protein genes were retained even in the absence of the nitroplast, whereas genes associated with nitrogen-demanding processes differed primarily in the persistence of elevated transcript abundance after dawn. Nitroplast-derived nitrogen may thus modulate the duration of biosynthesis-related gene expression within a shared host diel program. More broadly, our findings raise the possibility that the host’s diel regulatory programs provide a temporal framework for integrating the metabolic functions of a newly acquired organelle into its own cellular activities.

## Data availability

Sequencing data generated for this study will be made available at NCBI BioProject accession PRJNA701838.

## Author contribution

S.S., S.I., and Y.T. conceived the study and designed the analyses. K.H. isolated *B. bigelowii* strains FR-12 and HR19-19. S.S., S.I., and S.T. extracted DNA and RNA and performed preliminary analyses. Y.T. analyzed the data, and M.K. performed the phylogenetic analysis of LHC proteins. S.S. and Y.T. drafted the manuscript. All authors revised the manuscript and approved the final version.

## ACKNOWLEDGEMENTS

We thank Dr. Naohiro Kawamoto for constructive discussions. This work was funded by the RIKEN Pioneering Research Institute. Y.T. was supported by SPRING JPMJSP2108. K.H. was partly supported by JSPS KAKENHI 17K05694 and 24K09574. S.S. was partly supported by JSPS KAKENHI 22H05152 and 26H02101 and JST CREST Grant Number JPMJCR20S4. Computation time was provided by HOKUSAI, RIKEN.

## References

1. Foster, R. A. & Zehr, J. P. Diversity, genomics, and distribution of phytoplankton-Cyanobacterium single-cell symbiotic associations. Annu. Rev. Microbiol. 73, 435–456 (2019).

2. Foster, R. A. et al. The rate and fate of N2 and C fixation by marine diatom-diazotroph symbioses. ISME J. 16, 477–487 (2022).

3. Martínez-Pérez, C. et al. The small unicellular diazotrophic symbiont, UCYN-A, is a key player in the marine nitrogen cycle. Nat. Microbiol. 1, 16163 (2016).

4. Shiozaki, T. et al. Enhancing role of nitrogen fixation in biogeochemical cycles of the pacific Arctic. Glob. Chang. Biol. 32, e70910 (2026).

5. Zehr, J. P., Mellon, M. T. & Zani, S. New nitrogen-fixing microorganisms detected in oligotrophic oceans by amplification of Nitrogenase (nifH) genes. Appl. Environ. Microbiol. 64, 3444–3450 (1998).

6. Hagino, K., Onuma, R., Kawachi, M. & Horiguchi, T. Discovery of an endosymbiotic nitrogen-fixing cyanobacterium UCYN-A in Braarudosphaera bigelowii (Prymnesiophyceae). PLoS One 8, e81749 (2013).

7. Thompson, A. W. et al. Unicellular cyanobacterium symbiotic with a single-celled eukaryotic alga. Science 337, 1546–1550 (2012).

8. Coale, T. H. et al. Nitrogen-fixing organelle in a marine alga. Science 384, 217–222 (2024).

9. Tripp, H. J. et al. Metabolic streamlining in an open-ocean nitrogen-fixing cyanobacterium. Nature 464, 90–94 (2010).

10. Zehr, J. P., Shilova, I. N., Farnelid, H. M., Muñoz-MarínCarmen, M. D. C. & Turk-Kubo, K. A. Unusual marine unicellular symbiosis with the nitrogen-fixing cyanobacterium UCYN-A. Nat. Microbiol. 2, 16214 (2016).

11. Chakraborty, S., Zehr, J. P., Prášil, O., Mak, E. W. K. & Merico, A. Physiological mechanisms driving the global distribution of N2 fixation activity by UCYN-A. Sci. Adv. 12, eaee1273 (2026).

12. Landa, M., Turk-Kubo, K. A., Cornejo-Castillo, F. M., Henke, B. A. & Zehr, J. P. Critical role of light in the growth and activity of the marine N2-fixing UCYN-A symbiosis. Front. Microbiol. 12, 666739 (2021).

13. Bläsing, O. E. et al. Sugars and circadian regulation make major contributions to the global regulation of diurnal gene expression in Arabidopsis. Plant Cell 17, 3257–3281 (2005).

14. de Barros Dantas, L. L., et al. Circadian regulation of metabolism across photosynthetic organisms. Plant J. 116, 650–668 (2023).

15. Rinsky, M. et al. Temporal gene expression patterns in the coral Euphyllia paradivisa reveal the complexity of biological clocks in the cnidarian-algal symbiosis. Sci. Adv. 8, eabo6467 (2022).

16. Brouwer, P. et al. Metabolic adaptation, a specialized leaf organ structure and vascular responses to diurnal N2 fixation by Nostoc azollae sustain the astonishing productivity of Azolla ferns without nitrogen fertilizer. Front. Plant Sci. 8, 442 (2017).

17. Achom, M. et al. Plant circadian clock control of Medicago truncatula nodulation via regulation of nodule cysteine-rich peptides. J. Exp. Bot. 73, 2142–2156 (2022).

18. Mak, E. W. K. et al. Phagotrophy in the nitrogen-fixing haptophyte Braarudosphaera bigelowii. Environ. Microbiol. Rep. 16, e13312 (2024).

19. Muñoz-Marín, M. D. C. et al. The transcriptional cycle is suited to daytime N2 fixation in the unicellular Cyanobacterium “Candidatus atelocyanobacterium thalassa” (UCYN-A). MBio 10, (2019).

20. Timmis, J. N., Ayliffe, M. A., Huang, C. Y. & Martin, W. Endosymbiotic gene transfer: organelle genomes forge eukaryotic chromosomes. Nat. Rev. Genet. 5, 123–135 (2004).

21. Woodson, J. D. & Chory, J. Coordination of gene expression between organellar and nuclear genomes. Nat. Rev. Genet. 9, 383–395 (2008).

22. Sørensen, M. E. S., Stiller, M. L., Kröninger, L. & Nowack, E. C. M. Protein import into bacterial endosymbionts and evolving organelles. FEBS J. 292, 2992–3013 (2025).

23. Zones, J. M., Blaby, I. K., Merchant, S. S. & Umen, J. G. High-resolution profiling of a synchronized diurnal transcriptome from Chlamydomonas reinhardtii reveals continuous cell and metabolic differentiation. Plant Cell 27, 2743–2769 (2015).

24. Strenkert, D. et al. Multiomics resolution of molecular events during a day in the life of Chlamydomonas. Proc. Natl. Acad. Sci. U. S. A. 116, 2374–2383 (2019).

25. Suzuki, S. et al. Unstable Relationship Between Braarudosphaera bigelowii (= Chrysochromulina parkeae) and Its Nitrogen-Fixing Endosymbiont. Front. Plant Sci. 12, 749895 (2021).

26. Guillard, R. R. & Ryther, J. H. Studies of marine planktonic diatoms. I. Cyclotella nana Hustedt, and Detonula confervacea (cleve) Gran. Can. J. Microbiol. 8, 229–239 (1962).

27. Chklovski, A., Parks, D. H., Woodcroft, B. J. & Tyson, G. W. CheckM2: a rapid, scalable and accurate tool for assessing microbial genome quality using machine learning. Nat. Methods 20, 1203–1212 (2023).

28. Chaumeil, P.-A., Mussig, A. J., Hugenholtz, P. & Parks, D. H. GTDB-Tk v2: memory friendly classification with the genome taxonomy database. Bioinformatics 38, 5315–5316 (2022).

29. Bushmanova, E., Antipov, D., Lapidus, A. & Prjibelski, A. D. rnaSPAdes: a de novo transcriptome assembler and its application to RNA-Seq data. Gigascience 8, giz100 (2019).

30. Li, H. Minimap2: pairwise alignment for nucleotide sequences. Bioinformatics 34, 3094– 3100 (2018).

31. Hagino, K. et al. Taxonomic re-evaluation of the *Braarudosphaera bigelowii* species complex (Prymnesiophyceae). Phycologia 65, 159–176 (2026).

32. Katoh, K. & Standley, D. M. MAFFT multiple sequence alignment software version 7: improvements in performance and usability. Mol. Biol. Evol. 30, 772–780 (2013).

33. Chen, S., Zhou, Y., Chen, Y. & Gu, J. fastp: an ultra-fast all-in-one FASTQ preprocessor. Bioinformatics 34, i884–i890 (2018).

34. Kopylova, E., Noé, L. & Touzet, H. SortMeRNA: fast and accurate filtering of ribosomal RNAs in metatranscriptomic data. Bioinformatics 28, 3211–3217 (2012).

35. Grabherr, M. G. et al. Full-length transcriptome assembly from RNA-Seq data without a reference genome. Nat. Biotechnol. 29, 644–652 (2011).

36. Gilbert, D. G. Genes of the pig, Sus scrofa, reconstructed with EvidentialGene. PeerJ 7, e6374 (2019).

37. Tegenfeldt, F. et al. OrthoDB and BUSCO update: annotation of orthologs with wider sampling of genomes. Nucleic Acids Res. 53, D516–D522 (2025).

38. Chen, N. et al. Chromosome-scale genome assembly reveals insights into the evolution and ecology of the harmful algal bloom species Phaeocystis globosa Scherffel. iScience 27, 110575 (2024).

39. Patro, R., Duggal, G., Love, M. I., Irizarry, R. A. & Kingsford, C. Salmon provides fast and bias-aware quantification of transcript expression. Nat. Methods 14, 417–419 (2017).

40. Soneson, C., Love, M. I. & Robinson, M. D. Differential analyses for RNA-seq: transcript-level estimates improve gene-level inferences. F1000Res. 4, 1521 (2015).

41. Jones, P. et al. InterProScan 5: genome-scale protein function classification. Bioinformatics 30, 1236–1240 (2014).

42. Huerta-Cepas, J. et al. eggNOG 5.0: a hierarchical, functionally and phylogenetically annotated orthology resource based on 5090 organisms and 2502 viruses. Nucleic Acids Res. 47, D309–D314 (2019).

43. Zheng, J. et al. dbCAN3: automated carbohydrate-active enzyme and substrate annotation. Nucleic Acids Res. 51, W115–W121 (2023).

44. Hutchison, A. L., Allada, R. & Dinner, A. R. Bootstrapping and empirical Bayes methods improve rhythm detection in sparsely sampled data. J. Biol. Rhythms 33, 339–349 (2018).

45. Papadopoulos, J. S. & Agarwala, R. COBALT: constraint-based alignment tool for multiple protein sequences. Bioinformatics 23, 1073–1079 (2007).

46. Ashburner, M. et al. Gene ontology: tool for the unification of biology. The Gene Ontology Consortium. Nat. Genet. 25, 25–29 (2000).

47. Steenwyk, J. L., Buida, T. J., 3rd, Li, Y., Shen, X.-X. & Rokas, A. ClipKIT: A multiple sequence alignment trimming software for accurate phylogenomic inference. PLoS Biol. 18, e3001007 (2020).

48. Wong, T. K. F. et al. IQ-TREE 3: phylogenomic inference software using complex evolutionary models. Mol. Biol. Evol. 43, (2026).

49. Letunic, I. & Bork, P. Interactive Tree of Life (iTOL) v6: recent updates to the phylogenetic tree display and annotation tool. Nucleic Acids Res. 52, W78–W82 (2024).

50. Kumazawa, M. et al. Molecular phylogeny of fucoxanthin-chlorophyll a/c proteins from Chaetoceros gracilis and Lhcq/Lhcf diversity. Physiol. Plant. 174, e13598 (2022).

51. Li, G. et al. The nitrogen costs of photosynthesis in a diatom under current and future pCO2. New Phytol. 205, 533–543 (2015).

52. Poliner, E. et al. Transcriptional coordination of physiological responses in Nannochloropsis oceanica CCMP1779 under light/dark cycles. Plant J. 83, 1097–1113 (2015).

53. Kumazawa, M. et al. Evolutionary origin and photoprotective role of Lhcx in the centric diatom Chaetoceros gracilis. Plant Physiol. 201, kiag539 (2026).

54. Liefer, J. D. et al. The macromolecular basis of phytoplankton C:N:P under nitrogen starvation. Front. Microbiol. 10, 763 (2019).

55. Warner, J. R. The economics of ribosome biosynthesis in yeast. Trends Biochem. Sci. 24, 437–440 (1999).

56. Chen, J. et al. Transcriptomic insights into the shift of trophic strategies in mixotrophic dinoflagellate Lepidodinium in the warming ocean. ISME Commun. 4, ycae087 (2024).

57. Obiol, A. et al. Gene expression dynamics of natural assemblages of heterotrophic flagellates during bacterivory. Microbiome 11, 134 (2023).

58. Vermassen, A. et al. Cell wall hydrolases in bacteria: Insight on the diversity of cell wall amidases, glycosidases and peptidases toward peptidoglycan. Front. Microbiol. 10, 331 (2019).

59. Lessard, I. A. & Walsh, C. T. VanX, a bacterial D-alanyl-D-alanine dipeptidase: resistance, immunity, or survival function? Proc. Natl. Acad. Sci. U. S. A. 96, 11028–11032 (1999).

60. Li, E. H., et al. Diel remodeling and cellular integration of the nitroplast. bioRxivorg (2026) doi:10.64898/2026.04.11.717942.

61. Alipanah, L., Rohloff, J., Winge, P., Bones, A. M. & Brembu, T. Whole-cell response to nitrogen deprivation in the diatom Phaeodactylum tricornutum. J. Exp. Bot. 66, 6281–6296 (2015).

62. Liu, Z. et al. Changes in gene expression of Prymnesium parvum induced by nitrogen and phosphorus limitation. Front. Microbiol. 6, 631 (2015).

63. Schmollinger, S. et al. Nitrogen-sparing mechanisms in Chlamydomonas affect the transcriptome, the proteome, and photosynthetic metabolism. Plant Cell 26, 1410–1435 (2014).

64. Scarsini, M. et al. The transition toward nitrogen deprivation in diatoms requires chloroplast stand-by and deep metabolic reshuffling. Front. Plant Sci. 12, 760516 (2021).

65. Liu, Z., Campbell, V., Heidelberg, K. B. & Caron, D. A. Gene expression characterizes different nutritional strategies among three mixotrophic protists. FEMS Microbiol. Ecol. 92, fiw106 (2016).

66. Feeney, K. A. et al. Daily magnesium fluxes regulate cellular timekeeping and energy balance. Nature 532, 375–379 (2016).

67. de Melo, J. R. F. et al. Magnesium maintains the length of the circadian period in Arabidopsis. Plant Physiol. 185, 519–532 (2021).

68. Goldman, J. A. L. et al. Fe limitation decreases transcriptional regulation over the diel cycle in the model diatom Thalassiosira pseudonana. PLoS One 14, e0222325 (2019).

