## Supplementary material for "Conservation and Modulation of Host Diel Transcriptional Programs in Nitroplast-Bearing and Nitroplast-Free *Braarudosphaera bigelowii*"

#### Supplementary Figures

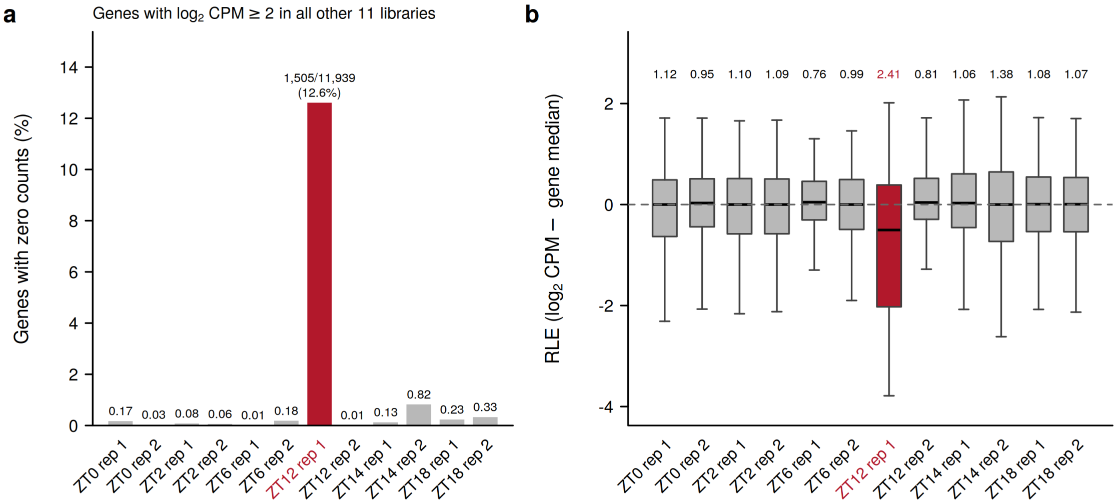


**Fig. S1 | Library quality control identifying HR19-19 ZT12 replicate 1 as an outlier library.**

Both panels were computed from the TMM-normalized $\log_2$ CPM values (prior count 2) of the 12 HR19-19 libraries after low-expression filtering (26,687 genes), i.e. before the library was excluded; zero counts correspond to the common floor value of $\log_2$ CPM. **a**, Dropout of consistently detected genes. For each library, the bar shows the percentage of genes with zero counts among the genes with $\log_2$ CPM $\geq 2$ in all other 11 libraries (10,257–11,939 genes per library; percentages are given above the bars, with the number of genes for ZT12 replicate 1). In ZT12 replicate 1 (red), 1,505 of 11,939 such genes (12.6%) had zero counts, compared with 0.01–0.82% in the other libraries, including ZT12 replicate 2 (0.01%). **b**, Relative log expression (RLE), defined for each gene as $\log_2$ CPM minus the median $\log_2$ CPM of that gene across the 12 libraries. Boxes show the interquartile range (IQR; values above the boxes), center lines the median and whiskers the 5th and 95th percentiles; the dashed line marks RLE = 0. ZT12 replicate 1 has a wider distribution (IQR 2.41 versus 0.76–1.38) and a lower median (−0.50 versus 0.00–0.05), reflecting the undetected genes (negative tail) and the increased sampling noise of the genes that were detected.

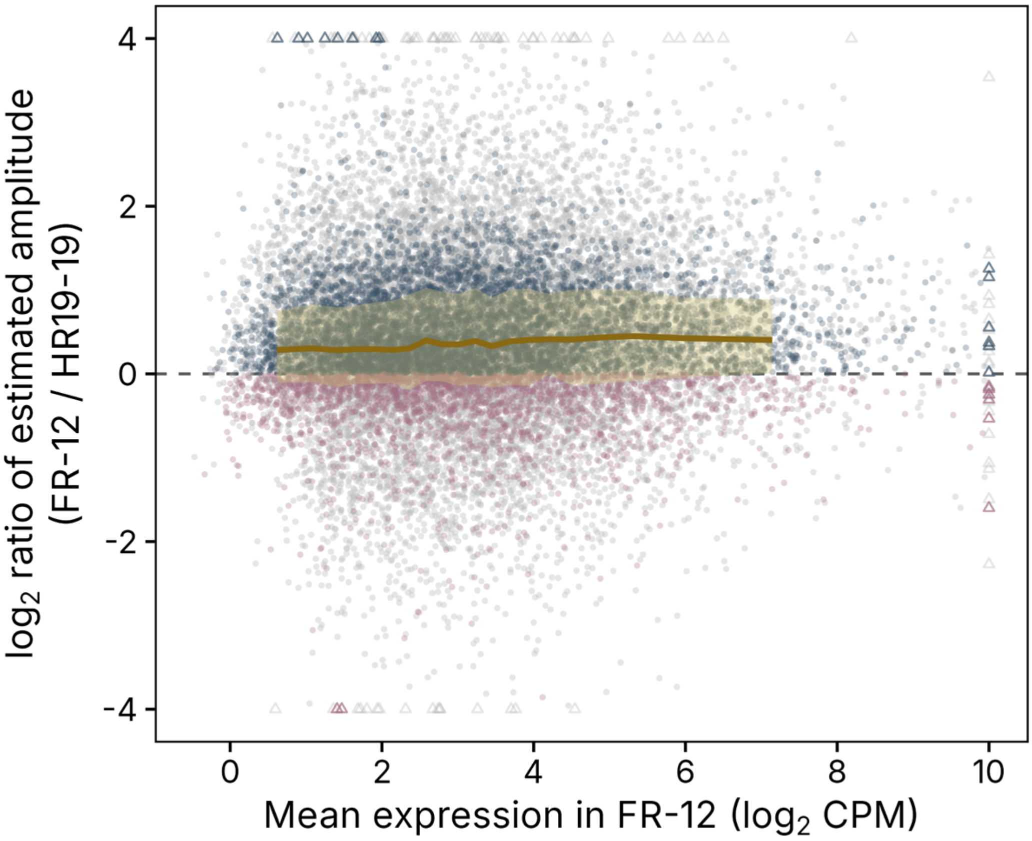


**Fig. S2 | Relationship between mean transcript abundance and the magnitude of diel variation in FR-12 and HR19-19.**

$Log_2$ ratio of the between-time-point standard deviation (SD) of transcript abundance (FR-12/HR19-19) plotted against mean expression in FR-12 (mean $\log_2$ CPM) for 19,667 genes with non-zero SDs in both strains. Genes with an SD of zero in either strain (n = 5,809) were excluded because the ratio was undefined. Points are colored according to the strain with the larger SD (blue, FR-12; mauve, HR19-19). The solid line and shaded band indicate the median and interquartile range, respectively, in 20 equal-count bins of mean expression. The dashed line indicates equal SDs between strains ($\log_2$ ratio = 0). Genes outside the plotted range (n = 110) are shown as open triangles at the axis limits.

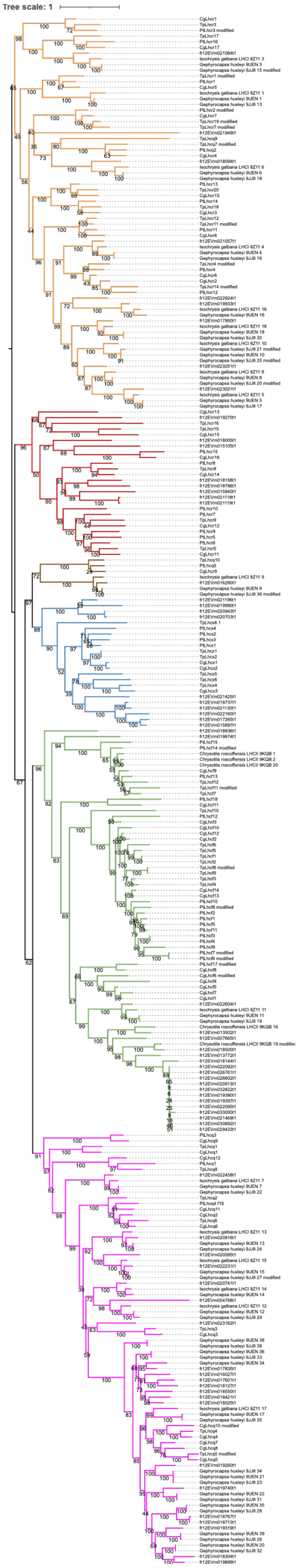

Tree scale: 1
CgLhcr1
TpLhcr3
PtLhcr3 modified
TpLhcr17
PtLhcr16
CgLhcr17
fr12EVm021064t1
Isochrysis galbana LHCI 8Z11 3
Gephyrocapsa huxleyi 9UEN 3
Gephyrocapsa huxleyi 9JJ8 15 modified
TpLhcr1 modified
PtLhcr1
CgLhcr5
Isochrysis galbana LHCI 8Z11 1
Gephyrocapsa huxleyi 9UEN 1
Gephyrocapsa huxleyi 9JJ8 13
PtLhcr2 modified
CgLhcr7
TpLhcr19 modified
TpLhcr7 modified
fr12EVm021949t1
TpLhcq9
TpLhcq7 modified
PtLhcq2
CgLhcr4
fr12EVm018094t1
Isochrysis galbana LHCI 8Z11 6
Gephyrocapsa huxleyi 9UEN 6
Gephyrocapsa huxleyi 9JJ8 18
PtLhcr13
TpLhcr20
CgLhcr10
PtLhcr14
TpLhcr18
CgLhcr3
TpLhcr12
TpLhcr11 modified
PtLhcr11
CgLhcr8
fr12EVm021057t1
Isochrysis galbana LHCI 8Z11 4
Gephyrocapsa huxleyi 9UEN 4
Gephyrocapsa huxleyi 9JJ8 16
TpLhcr4 modified
PtLhcr4
CgLhcr6
CgLhcr2
TpLhcr14 modified
PtLhcr12
fr12EVm022924t1
fr12EVm019933t1
Isochrysis galbana LHCI 8Z11 16
Gephyrocapsa huxleyi 9UEN 16
fr12EVm017950t1
Isochrysis galbana LHCI 8Z11 18
Gephyrocapsa huxleyi 9UEN 18
Gephyrocapsa huxleyi 9JJ8 30
Isochrysis galbana LHCI 8Z11 10
Gephyrocapsa huxleyi 9JJ8 21 modified
Gephyrocapsa huxleyi 9UEN 10
Gephyrocapsa huxleyi 9JJ8 25 modified
fr12EVm023251t1
Isochrysis galbana LHCI 8Z11 8
Gephyrocapsa huxleyi 9UEN 8
Gephyrocapsa huxleyi 9JJ8 20 modified
fr12EVm023021t1
Isochrysis galbana LHCI 8Z11 5
Gephyrocapsa huxleyi 9UEN 5
Gephyrocapsa huxleyi 9JJ8 17
CgLhcr13
fr12EVm019270t1
TpLhcr16
TpLhcr15
CgLhcr15
fr12EVm018005t1
fr12EVm015105t1
PtLhcr15
CgLhcr16
PtLhcr8
TpLhcr8
CgLhcr14
fr12EVm018158t1
fr12EVm018786t1
fr12EVm015840t1
fr12EVm021118t1
fr12EVm021119t1
PtLhcr10
PtLhcr7
TpLhcr9
CgLhcr12
PtLhcr9
PtLhcr5
PtLhcr6
TpLhcr5
CgLhcr11
TpLhcq10
PtLhcq5
CgLhcr9
Isochrysis galbana LHCI 8Z11 9
fr12EVm016280t1
Gephyrocapsa huxleyi 9UEN 9
Gephyrocapsa huxleyi 9JJ8 36 modified
fr12EVm021196t1
fr12EVm019990t1
fr12EVm020943t1
fr12EVm020703t1
TpLhcx6 1
PtLhcx4
PtLhcx2
PtLhcx3
PtLhcx1
TpLhcx1
TpLhcx2
CgLhcx1
CgLhcx2
TpLhcx5
TpLhcx6
TpLhcx4
CgLhcx3
fr12EVm021425t1
fr12EVm018737t1
fr12EVm021130t1
fr12EVm022160t1
fr12EVm017265t1
fr12EVm015897t1
fr12EVm018836t1
fr12EVm019874t1
PtLhcf15
PtLhcf14 modified
Chrysotila roscoffensis LHCII 9KQB 1
Chrysotila roscoffensis LHCII 9KQB 2
Chrysotila roscoffensis LHCII 9KQB 20
CgLhcf9
PtLhcf13
TpLhcf12
TpLhcf11 modified
TpLhcf7
PtLhcf18
CgLhcf11
TpLhcf10
PtLhcf12
CgLhcf3
CgLhcf10
CgLhcf12
CgLhcf2
TpLhcf6
TpLhcf5
TpLhcf1
TpLhcf2
TpLhcf8 modified
TpLhcf9
TpLhcf3
TpLhcf4
CgLhcf14
CgLhcf13
PtLhcf10
PtLhcf8 modified
PtLhcf2
PtLhcf1
PtLhcf5
PtLhcf11
PtLhcf3
PtLhcf4
PtLhcf9
PtLhcf7 modified
PtLhcf6 modified
PtLhcf17 modified
CgLhcf8
CgLhcf6 modified
CgLhcf4
CgLhcf5
CgLhcf7
CgLhcf1
fr12EVm022604t1
Isochrysis galbana LHCI 8Z11 11
Gephyrocapsa huxleyi 9UEN 11
Gephyrocapsa huxleyi 9JJ8 19
Chrysotila roscoffensis LHCII 9KQB 16
fr12EVm013502t1
fr12EVm007665t1
Chrysotila roscoffensis LHCII 9KQB 19 modified
fr12EVm018500t1
fr12EVm013772t1
fr12EVm018144t1
fr12EVm022092t1
fr12EVm026761t1
fr12EVm026602t1
fr12EVm020913t1
fr12EVm032822t1
fr12EVm019380t1
fr12EVm019397t1
fr12EVm022095t1
fr12EVm033000t1
fr12EVm021469t1
fr12EVm030892t1
fr12EVm029433t1
PtLhcq3
CgLhcq9
TpLhcq1
CgLhcq1
CgLhcq12
PtLhcq1
TpLhcq8
fr12EVm022458t1
Isochrysis galbana LHCI 8Z11 7
Gephyrocapsa huxleyi 9UEN 7
Gephyrocapsa huxleyi 9JJ8 22
TpLhcq2
PtLhcq4 f16
CgLhcq11
CgLhcq2
TpLhcq6
CgLhcq6
Isochrysis galbana LHCI 8Z11 13
fr12EVm020816t1
Gephyrocapsa huxleyi 9UEN 13
Gephyrocapsa huxleyi 9JJ8 24
fr12EVm020585t1
Isochrysis galbana LHCI 8Z11 15
fr12EVm022231t1
Gephyrocapsa huxleyi 9UEN 15
Gephyrocapsa huxleyi 9JJ8 27 modified
fr12EVm020741t1
Isochrysis galbana LHCI 8Z11 14
Gephyrocapsa huxleyi 9UEN 14
fr12EVm004768t1
Isochrysis galbana LHCI 8Z11 12
Gephyrocapsa huxleyi 9UEN 12
Gephyrocapsa huxleyi 9JJ8 29
fr12EVm023162t1
TpLhcq3
CgLhcq3
Gephyrocapsa huxleyi 9UEN 38
Gephyrocapsa huxleyi 9JJ8 38
Gephyrocapsa huxleyi 9UEN 36
Gephyrocapsa huxleyi 9JJ8 33
Gephyrocapsa huxleyi 9UEN 34
fr12EVm017835t1
fr12EVm016027t1
fr12EVm017601t1
fr12EVm018127t1
fr12EVm018550t1
fr12EVm018421t1
fr12EVm018025t1
Isochrysis galbana LHCI 8Z11 17
Gephyrocapsa huxleyi 9UEN 17
Gephyrocapsa huxleyi 9JJ8 35
CgLhcq10 modified
TpLhcq4
CgLhcq4
CgLhcq7
CgLhcq8
TpLhcq5 modified
CgLhcq5
fr12EVm019260t1
Gephyrocapsa huxleyi 9JJ8 34
Gephyrocapsa huxleyi 9UEN 21
Gephyrocapsa huxleyi 9JJ8 23
fr12EVm019740t1
Gephyrocapsa huxleyi 9UEN 22
Gephyrocapsa huxleyi 9JJ8 31
Gephyrocapsa huxleyi 9UEN 35
Gephyrocapsa huxleyi 9JJ8 28
fr12EVm018767t1
fr12EVm018713t1
fr12EVm019319t1
Gephyrocapsa huxleyi 9UEN 39
Gephyrocapsa huxleyi 9JJ8 26
Gephyrocapsa huxleyi 9UEN 20
Gephyrocapsa huxleyi 9JJ8 32
fr12EVm018304t1
fr12EVm019899t1
100 72 98 100 100 100 100 100 100
100 67 65 100 100 100
100 100 100 40 49 35 80 100 63 73 100 100 100 56
100 98 100 100 58 100 100 44 100
100 89 100 96 91 98 99 43 85 100 91
72 100 100 99 100 92 100 89 100 100 91 60 87 100 100 87 100 100 100
68 67 72 100 96 67 88 100 100 94 50 93 98 95 99 100 90
100 88 44 100 100 97 96 100
100 24 72 100 99 100 97
39 100 100 88 71 65 86 90 97 100 97 100 52 78 100 100 39 100 100 100 100 100
94 100 65 99 100 96 55 56 53 67 56 57 92 100
90 100 100 100 100 100 78 99 63 100 100 99 100 77 100
100 100 100 69 85 93 100 99 79 100 90 95 100 62
100 66 100 90 99 98 67 100 99 100 99
100 100 95 100 98 98 100 88 65 9 6 24 25 9 18 46 51
100 100 91 100 97 97 100 99 82 100
100 81 98 92 99 100 100 97 99 100 92 100 100 100 100
38 100 100 72 98 100 100 45 63 100 59
100 100 68 95 100 77 91 100 73 95 98 83
99 100 96 100 100 98 96 76 100 85
100 100 95 100 100 100 44 100 100 100 100 100 69 100 100 100

**Fig. S3 | Maximum-likelihood phylogeny of LHC proteins in haptophytes and diatoms.**

The tree was inferred from an alignment of 272 sequences (929 sites after trimming) using IQ-TREE v3 under the Q.pfam+F+R7 model. Numbers at the nodes indicate ultrafast bootstrap support values (%, 1,000 replicates). Branch colors indicate LHC subfamilies defined by Kumazawa et al. (2022): orange, Lhcr; red, Lhcz; brown, CgLhcr9-homologs; blue, Lhcx; green, Lhcf; and magenta, Lhcq. Sequence names are as follows: Cg, *Chaetoceros gracilis*; Pt, *Phaeodactylum tricornutum*; Tp, *Thalassiosira pseudonana*; fr12EVm, *Braarudosphaera bigelowii* (transcriptome); and *Gephyrocapsa huxleyi*, *Isochrysis galbana*, and *Chrysotila roscoffensis*, followed by the PDB ID and the chain number of the LHC proteins in each structure. “modified” indicates sequences that were manually trimmed or edited. The scale bar indicates the number of amino acid substitutions per site.

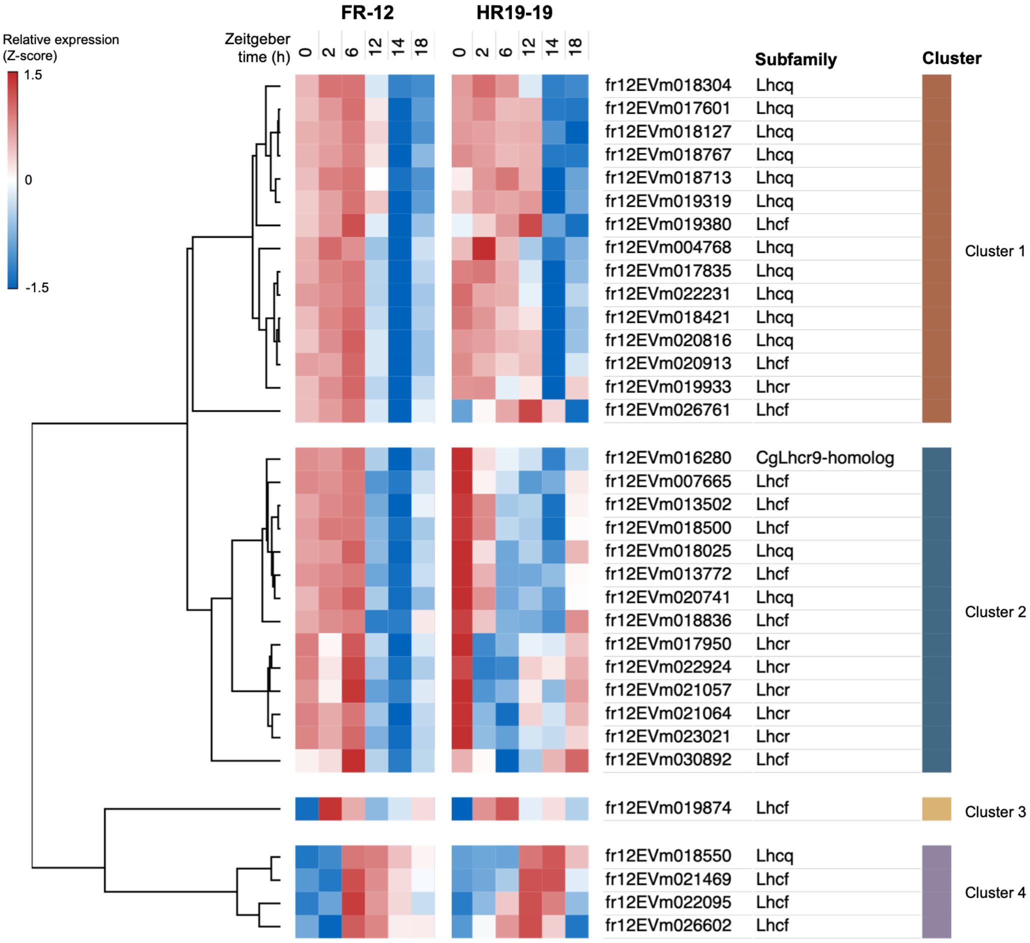

**Fig. S4 | Diel expression profiles of the putative light-harvesting antenna genes rhythmic in both FR-12 and HR19-19.**

Heatmap of the 34 LHC genes of the Lhcr, CgLhcr9-homolog, Lhcf and Lhcq subfamilies that were rhythmic in both strains. Colors show Z-scores of replicate-averaged $\log_2$ CPM, calculated separately for each gene and strain across the six time points (in HR19-19, the ZT12 value is that of the single library retained at this time point). Genes were hierarchically clustered using one minus Pearson correlation and average linkage applied to the concatenated profiles of both strains, and the dendrogram was cut into four clusters. The fixed color scale ranges from −1.5 (blue) through 0 (white) to +1.5 (red), with values outside this range shown in the end colors.

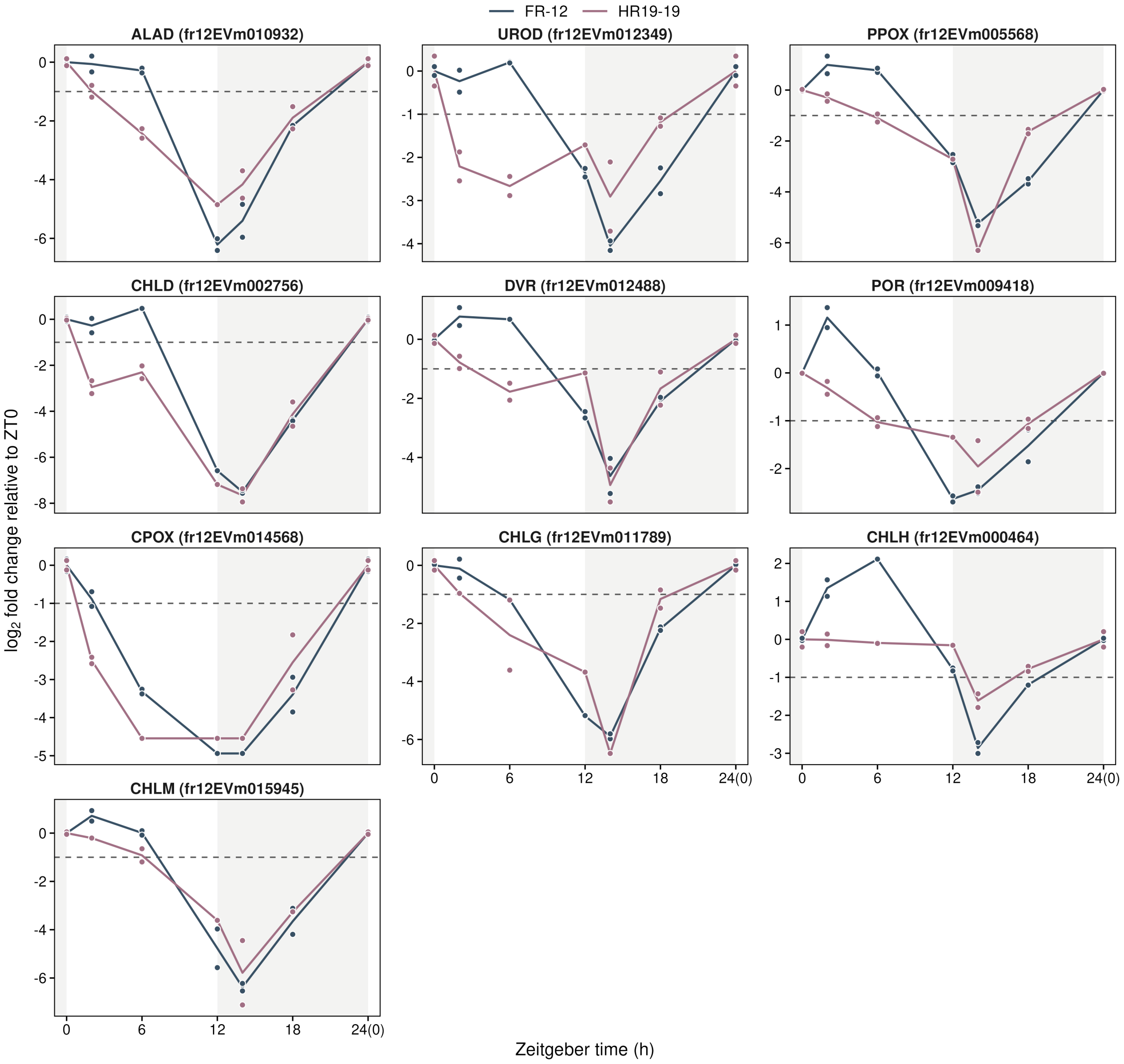


**Fig. S5 | Diel expression of chlorophyll biosynthesis genes that peaked at ZT0 in HR19-19.**

Diel expression of the ten chlorophyll-biosynthesis genes that were rhythmic in both strains and peaked at ZT0 in HR19-19 (Materials and Methods). The first six genes (ALAD to POR) decreased to half of their ZT0 level or less by ZT6 in HR19-19 but not in FR-12; CPOX and CHLG decreased in both strains, and CHLH and CHLM in neither. For each strain, $\log_2$ CPM is shown relative to the mean of the two ZT0 libraries of the same strain (0, ZT0 level), and the dashed line marks half of the ZT0 level. Lines connect replicate means and points show individual biological replicates (in HR19-19, a single library at ZT12); blue, FR-12; mauve, HR19-19. Values at ZT0 are repeated at ZT24, and gray shading indicates the dark period. ALAD, 5-aminolevulinate dehydratase; UROD, uroporphyrinogen decarboxylase; PPOX, protoporphyrinogen oxidase; CHLD, Mg-chelatase subunit D; DVR, divinyl chlorophyllide *a* 8-vinyl reductase; POR, light-dependent protochlorophyllide oxidoreductase; CPOX, coproporphyrinogen III oxidase; CHLG, chlorophyll synthase; CHLH, Mg-chelatase subunit H; CHLM, Mg-protoporphyrin IX methyltransferase.

### Supplementary Tables

**Table S1 | Metagenome-assembled genomes (MAGs) of bacteria in the *B. bigelowii* FR-12 culture.**

The 35 bacterial MAGs were recovered from the FR-12 culture metagenomes (NCBI BioProject PRJNA701838; https://www.ncbi.nlm.nih.gov/bioproject/PRJNA701838). Genome quality and taxonomic affiliation were assessed using CheckM2 and GTDB-Tk, respectively. The 32 MAGs with estimated contamination < 5% were used for bacterial-read filtering prior to reference transcriptome assembly. GC content is the percentage of guanine and cytosine bases; scaffold N50 is the length of the shortest scaffold among the longest scaffolds that together account for at least half of the assembly length; CDS, coding sequences. The closest placement reference is the reference genome accession reported by GTDB-Tk. A dash (–) indicates that a taxonomic assignment at the indicated rank or a closest placement reference was not reported.

**Table S2 | Sequence statistics, read support and BUSCO completeness of the de novo reference transcriptome of B. bigelowii.**

**a** Statistics for the curated transcript set assembled from two FR-12 libraries enriched for eukaryotic mRNA using Trinity, rnaSPAdes and EvidentialGene. Genes are groups of transcripts sharing a PublicGeneID in the EvidentialGene *.pubids file; transcripts per gene is the number of transcripts divided by the number of genes. N50 is the length of the shortest transcript among the longest transcripts that together account for at least half of the total transcript length. GC content is the percentage of guanine and cytosine bases; N denotes ambiguous bases (0.05% of the total length). Reads mapped is the Salmon mapping rate for the reads used for assembly against the retained (EvidentialGene “okay”) transcript set. **b** Benchmarking Universal Single-Copy Orthologs (BUSCO v6.0.0; eukaryota_odb12) assessment of all transcripts and of one representative sequence per gene. C, complete (S + D); S, single-copy; D, duplicated; F, fragmented; M, missing; n, total ortholog groups searched. Percentages are relative to n.

**Table S3 | Read counts, rRNA content and mapping to the reference transcriptome of the diel RNA-seq libraries of nitroplast-bearing FR-12 and nitroplast-free HR19-19 of *B. bigelowii*.**

Read pairs remaining after adapter trimming and quality filtering with fastp were used for rRNA identification and transcript quantification. Ribosomal RNA (rRNA) reads were identified using SortMeRNA; the two reads of a pair were counted separately, and percentages are relative to twice the number of quality-filtered read pairs. Mapping to the reference transcriptome was performed with Salmon; percentages are relative to the number of quality-filtered read pairs. Mean values are calculated across libraries used for diel expression analysis; ratios are the HR19-19 means divided by the FR-12 means (–, not calculated). † indicates the excluded HR19-19 ZT12_REP1 library (Fig. S1), which was not included in the mean. ZT, Zeitgeber time (h; ZT0 and ZT12 denote the lights-on and lights-off transitions, respectively; samples were collected immediately before each transition). REP, biological replicate.

**Table S4 | Genes encoding putative nitroplast-targeted proteins of *B. bigelowii* and their diel expression.**

The 188 genes encode host proteins putatively imported into the nitroplast (UCYN-A), identified by two criteria: a reciprocal best hit significantly enriched in isolated UCYN-A in the proteomic data of Coale et al. (2024) and a C-terminal UCYN-A transit peptide (uTP) (Materials and Methods). Gene IDs are PublicGeneIDs assigned by EvidentialGene to groups of transcripts in the FR-12 reference transcriptome. Orthologous group is the eggNOG orthologous group at the root (broadest taxonomic) level assigned with eggNOG-mapper. COG category (one-letter codes of Clusters of Orthologous Genes functional categories) and Description are reproduced from the eggNOG-mapper output; they describe the narrowest orthologous group of each gene and can therefore differ within a root-level group. Expression is given as $\log_2$ counts per million (CPM) after trimmed mean of M values (TMM) normalization (prior count = 2); in HR19-19, ZT12 is represented by a single library. GammaBH is the Benjamini–Hochberg-adjusted Gamma P value from BooteJTK, calculated using the five time points with two replicates in both strains (excluding ZT12); genes with GammaBH $< 0.05$ were classified as rhythmic. Rhythmic in indicates the strains in which the gene was rhythmic. For the genes rhythmic in both strains (Fig. 2), Acrophase is the time at which a 24-h cosine curve fitted to the replicate-averaged $\log_2$ CPM at the six time points reaches its maximum, and Pearson’s $r$ is the correlation coefficient between the replicate-averaged $\log_2$ CPM of the two strains at the six time points. Between-time-point SD, a measure of diel amplitude, is the standard deviation of $\log_2$ CPM between the five time points with two replicates in both strains, estimated after accounting for variation between replicates (Materials and Methods). Genes are grouped by the strains in which they were rhythmic and are ordered by acrophase in FR-12 (genes rhythmic in both strains) or by gene ID (other genes). A dash (–) indicates no assignment by eggNOG-mapper, a gene below the low-expression filter in HR19-19 (fr12EVm022364), or a gene not rhythmic in both strains, in the corresponding columns.

#### Table S5 | Gene Ontology (GO) terms significantly enriched in the peak-timing clusters of rhythmic genes in nitroplast-bearing FR-12.

Rhythmic genes of FR-12 were grouped into six peak-timing clusters according to the sampled time point (ZT0, ZT2, ZT6, ZT12, ZT14 or ZT18) at which their replicate-averaged transcript abundance ($\log_2$ counts per million) was highest. Enrichment of Gene Ontology (GO) terms in each cluster was tested with topGO against the background of all rhythmic genes assigned to the clusters, separately for each ontology (Materials and Methods). A term is listed when FDR $< 0.05$, P (weight01) $< 0.05$ and at least three genes in the cluster were annotated with it; a term enriched in two clusters is listed for both. Peak-timing cluster, cluster in which the term was enriched. GO ID, GO term identifier; BP, biological process; MF, molecular function; CC, cellular component. Enrichment was assessed using Fisher’s exact test in topGO. The background comprised rhythmic genes with GO annotations in the relevant ontology; Genes in cluster and Genes in background give the respective numbers. Annotated and Significant are the numbers of genes annotated with the term in the background and in the cluster, respectively; Expected = Annotated × (Genes in cluster / Genes in background). Fold enrichment = Significant / Expected; $\log_2$ fold enrichment = $\log_2[(\text{Significant} + 0.5)/(\text{Expected} + 0.5)]$. P (classic), P (weight01) and P (elim) are P values obtained with the respective topGO algorithms; FDR (false discovery rate) denotes the Benjamini–Hochberg-adjusted P (classic) within each cluster and ontology. The significance criteria were FDR $< 0.05$, P (weight01) $< 0.05$ and at least three genes annotated with the term in the cluster.

**Table S6 | Gene Ontology (GO) terms significantly enriched in the peak-timing clusters of rhythmic genes in nitroplast-free HR19-19.**

Rhythmic genes of HR19-19 were grouped into six peak-timing clusters according to the sampled time point (ZT0, ZT2, ZT6, ZT12, ZT14 or ZT18) at which their replicate-averaged transcript abundance ($\log_2$ counts per million) was highest. Enrichment of Gene Ontology (GO) terms in each cluster was tested with topGO against the background of all rhythmic genes assigned to the clusters, separately for each ontology (Materials and Methods). A term is listed when FDR $< 0.05$, P (weight01) $< 0.05$ and at least three genes in the cluster were annotated with it; a term enriched in two clusters is listed for both. Peak-timing cluster, cluster in which the term was enriched. GO ID, GO term identifier; BP, biological process; MF, molecular function; CC, cellular component. Enrichment was assessed using Fisher’s exact test in topGO. The background comprised rhythmic genes with GO annotations in the relevant ontology; Genes in cluster and Genes in background give the respective numbers. Annotated and Significant are the numbers of genes annotated with the term in the background and in the cluster, respectively; Expected = Annotated × (Genes in cluster / Genes in background). Fold enrichment = Significant / Expected; $\log_2$ fold enrichment = $\log_2[(\text{Significant} + 0.5)/(\text{Expected} + 0.5)]$. P (classic), P (weight01) and P (elim) are P values obtained with the respective topGO algorithms; FDR (false discovery rate) denotes the Benjamini–Hochberg-adjusted P (classic) within each cluster and ontology. The significance criteria were FDR < 0.05, P (weight01) < 0.05 and at least three genes annotated with the term in the cluster.

**Table S7 | Anchor Gene Ontology (GO) terms defining the 23 functional categories used to classify enriched GO terms.**

To compare the timing of cellular functions between the strains (Fig. 3c), the Gene Ontology (GO) terms significantly enriched in the peak-timing clusters of each strain (Tables S5 and S6) were assigned to 23 functional categories, each defined by the anchor GO terms listed here (201 in total). An enriched term was assigned to a category when the term itself or one of its ancestors in the GO graph (is_a, part_of and regulates relations) was an anchor term of that category; anchor terms that were ancestors of another anchor term found for the same enriched term were disregarded (Materials and Methods). Enriched GO terms assigned gives the number of enriched terms assigned through each anchor in each strain. A term with multiple remaining anchors was counted for each of them, so the sum across anchors can exceed the number of distinct enriched terms in a category. GO ID, GO term identifier; BP, biological process; MF, molecular function; CC, cellular component.

**Table S8 | Hierarchical clusters and diel expression profiles of 34 putative light-harvesting antenna genes rhythmic in both strains.**

Gene IDs are PublicGeneIDs assigned by EvidentialGene to groups of transcripts in the FR-12 reference transcriptome. The genes belong to the Lhcr, Lhcf, Lhcq and CgLhcr9-homolog subfamilies of light-harvesting complex (LHC) proteins, as assigned by phylogenetic analysis (Fig. S3). Photosystem association: PSI, inferred ortholog of an LHC resolved in a published photosystem I (PSI)-LHCI structure of haptophytes or diatoms; NA, not assigned for lack of structural evidence (association with PSI is not excluded). LHC subfamily: subfamily assigned from the position of the sequence in the phylogenetic tree of LHC proteins (Fig. S3). Cluster: cluster obtained by hierarchical clustering of the genes in Morpheus (distance, one minus Pearson correlation; average linkage) based on the 12-value profiles formed by concatenating the Z-scores of the two strains. Z-score: replicate-averaged $\log_2$ CPM (counts per million) standardized across the six time points, separately for each gene and strain; in HR19-19, the ZT12 value is that of the single library retained at this time point.

#### Table S9 | Chlorophyll a biosynthesis genes of *B. bigelowii* and their diel expression.

The 26 genes were identified by enzyme-specific KEGG Orthology (KO) identifiers of KEGG pathway map00860, assigned with eggNOG-mapper, together with the corresponding InterPro annotation from InterProScan (Materials and Methods). Gene IDs are PublicGeneIDs assigned by EvidentialGene to groups of transcripts in the FR-12 reference transcriptome. KO and InterPro entry are identifiers of the orthologous group and the protein family or domain, respectively. Expression is given as $\log_2$ counts per million (CPM) after trimmed mean of M values (TMM) normalization (prior count = 2). GammaBH is the Benjamini–Hochberg-adjusted Gamma P value from BooteJTK, calculated using the five time points with two replicates in both strains (excluding ZT12); genes with GammaBH $< 0.05$ were classified as rhythmic. Peak time is the sampled time point with the highest replicate-averaged $\log_2$ CPM among the six time points (ties assigned to the earlier time point). $\text{Log}_2$ fold change, ZT6 vs ZT0, is the difference between the replicate-averaged $\log_2$ CPM at ZT6 and ZT0 within a strain; a value of $-1$ or less indicates a decrease to half of the ZT0 level or less. A dash (–) in the expression-related columns indicates that the gene did not pass the low-expression filter in that strain.

#### Table S10 | Genes encoding cytosolic ribosomal proteins, translation initiation factors and aminoacyl-tRNA synthetases of *B. bigelowii* and their diel expression.

The table lists 74 cytosolic ribosomal protein (RP) genes, 31 translation initiation factor (eIF) genes and 44 aminoacyl-tRNA synthetase (aaRS) genes. The gene sets were curated from KEGG Orthology (KO) assignments obtained with eggNOG-mapper and from protein family and domain annotations obtained with InterProScan (Materials and Methods). Gene IDs are PublicGeneIDs assigned by EvidentialGene to groups of transcripts in the FR-12 reference transcriptome. For RPs, Group indicates the large (60S) or small (40S) subunit; for eIFs, the corresponding factor group; and for aaRSs, the amino acid designation. Cytosolic and organellar aaRS isoforms were not distinguished. KO and InterPro entry are identifiers of the orthologous group and the integrated protein family or domain; where no KO is given, a FunFam-based functional description is provided. EC, Enzyme Commission number. Expression is given as $\log_2$ counts per million (CPM) after trimmed mean of M values (TMM) normalization (prior count = 2). GammaBH is the Benjamini–Hochberg-adjusted Gamma P value from BooteJTK, calculated using the five time points with two replicates in both strains (excluding ZT12); genes with GammaBH $< 0.05$ were classified as rhythmic. Peak time is the sampled time point with the highest replicate-averaged $\log_2$ CPM among the six time points (ties assigned to the earlier time point). Peak-to-trough ratio is 2 raised to the difference between the highest and lowest replicate-averaged $\log_2$ CPM across the six time points. $\text{Log}_2$ fold change, ZT2 vs ZT0, is the difference between replicate-averaged $\log_2$ CPM at ZT2 and ZT0 within a strain. A dash (–) indicates no KO assignment, a signature not integrated into InterPro, or a gene below the low-expression filter in the strain, in the corresponding columns.
